# Dimensionality of Molecular Crowding Regulates Protein Recruitment and Signaling at Membrane Interfaces

**DOI:** 10.64898/2026.12.07.771948

**Authors:** Ru-Hsuan Bai, Wei-Tsung Wong, Pei-Tzu Huang, Wen-Xin Liu, Ming-Chang Yu, Ping-Ting Lin, Yi-Nan Wu, Jia-Cherng Horng, Chun-Wei Lin

## Abstract

Cellular plasma membranes are densely crowded two-dimensional (2D) interfaces, yet how macromolecular crowding and crowding-driven phase transitions quantitatively regulate membrane-associated reactions remains poorly understood. Here, we systematically dissect interfacial crowding by separating protein recruitment and dissociation (perpendicular to the membrane) from in-plane catalysis (parallel to the membrane) on supported lipid bilayers using PEGylated lipids (PEG5000-PE), membrane-anchored mCherry, and soluble bulk crowders. Homogeneous 2D surface crowding linearly suppresses protein recruitment via steric shielding and couples with membrane phase transitions to strongly promote dissociation. Conversely, three-dimensional (3D) bulk crowding does not dissociate pre-bound proteins but diverges sharply by binding chemistry, sterically interfering with multivalent His-tag/Ni-NTA coordination to limit binding enhancement while increasing single-step thiol–maleimide conjugation by approximately 3 orders of magnitude. In the reconstituted Ras–SOScat system, crowding-driven surface condensation reverses recruitment inhibition through crowder-specific mechanisms, with polymer-like PEG5000-PE condensates acting as nonspecific recruitment hubs and compact mCherry condensates concentrating Ras–SOScat complexes in complementary domains. For in-plane enzymatic reactions, homogeneous 2D crowding accelerates both TEV proteolysis and Ras nucleotide exchange several-fold, whereas surface condensation inverts this acceleration into rapid kinetic arrest via reactant immobilization. Finally, reconstituting TEV proteolysis on live-cell membranes reveals that native cell-surface crowding suppresses tethered recruitment and shifts cleavage to a bulk collision-driven regime, requiring enzyme concentrations approximately 200-fold higher than on uncrowded giant unilamellar vesicles. Together, these findings establish macromolecular crowding and surface phase transitions as active physical regulators that transform lipid bilayers into structured, multilayered interfaces governing cellular signaling.

## Introduction

Macromolecular crowding is a ubiquitous feature of biological systems, manifesting both in the three-dimensional cytoplasm and at two-dimensional membrane interfaces. In the cytosol, proteins, nucleic acids, and other macromolecules collectively occupy a substantial fraction of the cellular volume, imposing steric exclusion and restricting molecular diffusion (1–3). These spatial constraints alter effective concentrations, limit conformational freedom, and reshape reaction landscapes, thereby modulating protein folding, structural stability, intermolecular association, and enzymatic reaction kinetics (4–12). In addition to these gradual effects, crowding can promote phase separation and microcompartmentation, providing a physical mechanism for organizing biochemical reactions in space (13–15). Together, these studies establish crowding as a fundamental determinant of biochemical behavior in cells.

In addition to the cytoplasm, the plasma membrane constitutes a highly crowded and heterogeneous two-dimensional environment composed of diverse lipids and abundant integral membrane proteins, many of which are further decorated with glycans (16–18). Recruitment of cytoplasmic proteins to the membrane surface further amplifies molecular crowding, making it an intrinsic and defining feature of membrane-associated processes. The membrane thus serves as a highly organized two-dimensional reaction platform, where receptor activation, signal transduction, and molecular assembly take place with enhanced efficiency (19–21).

Compared with reactions in three-dimensional solution, interactions confined to the membrane plane occur under restricted diffusion, which increases effective local concentrations, promotes clustering, and facilitates localized signal propagation (22–25). This reduced dimensionality can strongly enhance reaction rates and selectivity, thereby shaping cellular signaling outcomes (26–28).

To better approximate physiological conditions, numerous in vitro studies have employed synthetic macromolecular crowders to mimic intracellular environments and to investigate how crowding in three-dimensional solution influences enzymatic activity (29–32). More recently, crowding-induced liquid–liquid phase separation has been shown to generate enzyme-rich condensates that markedly enhance catalytic efficiency (33). Importantly, phase separation is not restricted to bulk solution. Membrane-tethered proteins can also undergo liquid-like condensation at membrane interfaces, as demonstrated by studies in which intrinsically disordered proteins anchored to lipid membranes form dynamic condensates with properties similar to those observed in solution (34).

Despite these advances, a systematic and quantitative understanding of how membrane crowding—and crowding-induced phase transitions—regulates the kinetics of membrane-associated enzymatic reactions remains lacking. Previous work comparing enzymatic reactions across different dimensionalities has shown that confining reactions to two-dimensional membranes can substantially enhance reaction rates by increasing local molecular concentrations (35). In our recent study, we demonstrated that enzymatic reactions are dictated by the two-dimensional membrane environment, highlighting the profound impact of spatial confinement on reaction kinetics (35).

In parallel, we and others have observed that molecular crowding can drive membrane phase separation through either PEGylated lipids or membrane-bound proteins, leading to large-scale reorganization of membrane-associated components. A complementary preprint study further explores related crowding-driven membrane organization phenomena using orthogonal experimental approaches (36). Together, these studies motivate a unified investigation of how molecular crowding governs protein recruitment, spatial organization, and enzymatic activity at membrane interfaces.

In this work, we systematically dissect how macromolecular crowding regulates membrane-associated biochemical reactions by separating interfacial protein recruitment and dissociation (perpendicular to the membrane) from in-plane enzymatic catalysis (parallel to the membrane). Using PEGylated lipids (PEG5000-PE) and membrane-anchored globular proteins (mCherry) as surface crowders on supported lipid bilayers (SLBs), alongside soluble macromolecules in the bulk solution, we independently tune 2D surface crowding and 3D bulk crowding across homogeneous and phase-separated regimes. We evaluate interfacial binding across reversible His-tag/Ni-NTA coordination and irreversible thiol–maleimide conjugation pathways, together with two mechanistically distinct enzymatic systems, TEV proteolytic cleavage and SOScat-catalyzed Ras nucleotide exchange. Finally, by combining transient transfection with nanodisc-mediated lipid delivery, we reconstitute TEV proteolysis directly on live-cell plasma membranes and benchmark these measurements against uncrowded giant unilamellar vesicles (GUVs) to assess the physiological impact of native cell-surface crowding. Together, this study establishes macromolecular crowding and crowding-driven surface organization as active physical regulators that transform the lipid bilayer into a structured, multilayered interface governing cellular signaling.

## Results

### Dimensionality-Dependent Regulation of Interfacial Protein Trafficking by Molecular Crowding

To investigate how the dimensionality of molecular crowding regulates interfacial trafficking between the 3D bulk solution and the 2D membrane, we first introduced controlled levels of surface crowding onto supported lipid bilayers (SLBs) by incorporating varying molar percentages of PEGylated phospholipids (PEG5000-PE) (Figure 1). To probe membrane recruitment across distinct binding regimes, we employed two distinct fluorescent reporters, mNeonGreen and mCherry, for reversible and irreversible attachment, respectively. Reversible recruitment was mediated by coordination between an N-terminal His -tag on mNeonGreen and Ni-NTA lipids in the bilayer. For irreversible covalent attachment, we specifically selected mCherry because its sequence inherently lacks native cysteine residues, enabling site-specific thiol–maleimide conjugation via a single engineered N-terminal cysteine without off-target labeling. Accordingly, mCherry was covalently recruited to maleimide-functionalized lipids (MCC-PE), which were maintained at a constant 4 mol % across all SLB compositions.

**Figure 1.**
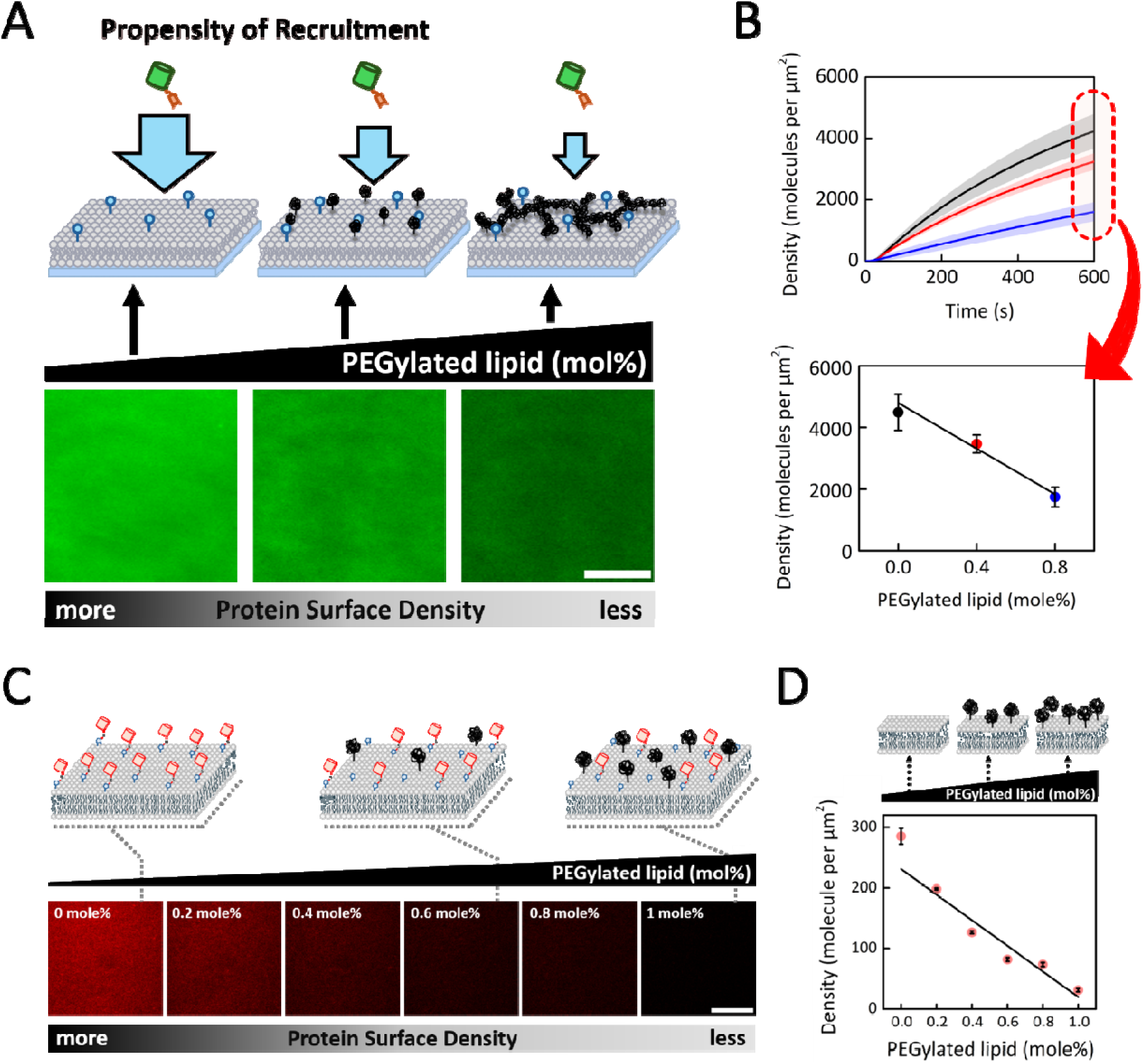
Modulation of reversible and irreversible protein recruitment to supported lipid bilayers (SLBs) by membrane surface crowding. (A) Schematic illustration and representative TIRF images of the reversible recruitment of His -tagged mNeonGreen via His-tag/Ni-NTA coordination to SLBs containing 0–1 mol % PEG5000-PE, showing a homogeneous lateral distribution of membrane-bound mNeonGreen across different surface densities. Scale bar: 8 μm. (B) Quantitative analysis of mNeonGreen surface density on SLBs, demonstrating a linear decrease as the molar percentage of PEG5000-PE increases. (C) Schematic illustration and representative TIRF images of the irreversible covalent recruitment of cysteine-engineered mCherry via thiol–maleimide conjugation to SLBs containing 0–1 mol % PEG5000-PE, likewise showing a homogeneous lateral distribution of membrane-bound mCherry across different surface densities. Scale bar: 20 μm. (D) Quantitative analysis of mCherry surface density on SLBs, showing an inverse dependence on the molar percentage of PEG5000-PE.

To quantify membrane recruitment across varying levels of surface crowding, we measured the fluorescence increase of mNeonGreen and mCherry on the bilayer following protein incubation using total internal reflection fluorescence (TIRF) microscopy. These fluorescence intensities were subsequently converted into the corresponding number of membrane-bound molecules through calibration procedures (Figure S1). Figure 1 shows schematic illustrations and representative TIRF images of mNeonGreen and mCherry recruited onto SLBs containing 0–1 mol % PEG5000-PE. For both proteins, fluorescence intensity decreased progressively as the molar percentage of PEG5000-PE increased, demonstrating that elevated surface crowding inhibits molecular recruitment to the membrane. Under the highest crowding regime, where dense lateral packing induces a conformational transition in the surface-tethered PEG chains, recruitment of both fluorescent proteins was substantially suppressed.

In addition to membrane recruitment, we also investigated how surface crowding regulates the dissociation of mNeonGreen from SLBs (Figure 2). Notably, mNeonGreen dissociation exhibited a nonmonotonic dependence on the level of surface crowding. Specifically, dissociation was initially suppressed on SLBs containing 0.4 mol % PEG5000-PE before rising to a local maximum at 0.8 mol % PEG5000-PE, where the surface-tethered PEG chains begin to undergo the phase transition due to the crowding effect (36). Beyond this local maximum, dissociation decreased at 1.0 mol % PEG5000-PE to a level comparable to that observed on uncrowded SLBs. Above 1.0 mol % PEG5000-PE, where the PEG layer becomes highly condensed, mNeonGreen dissociation increased progressively with rising PEG5000-PE content.

**Figure 2.**
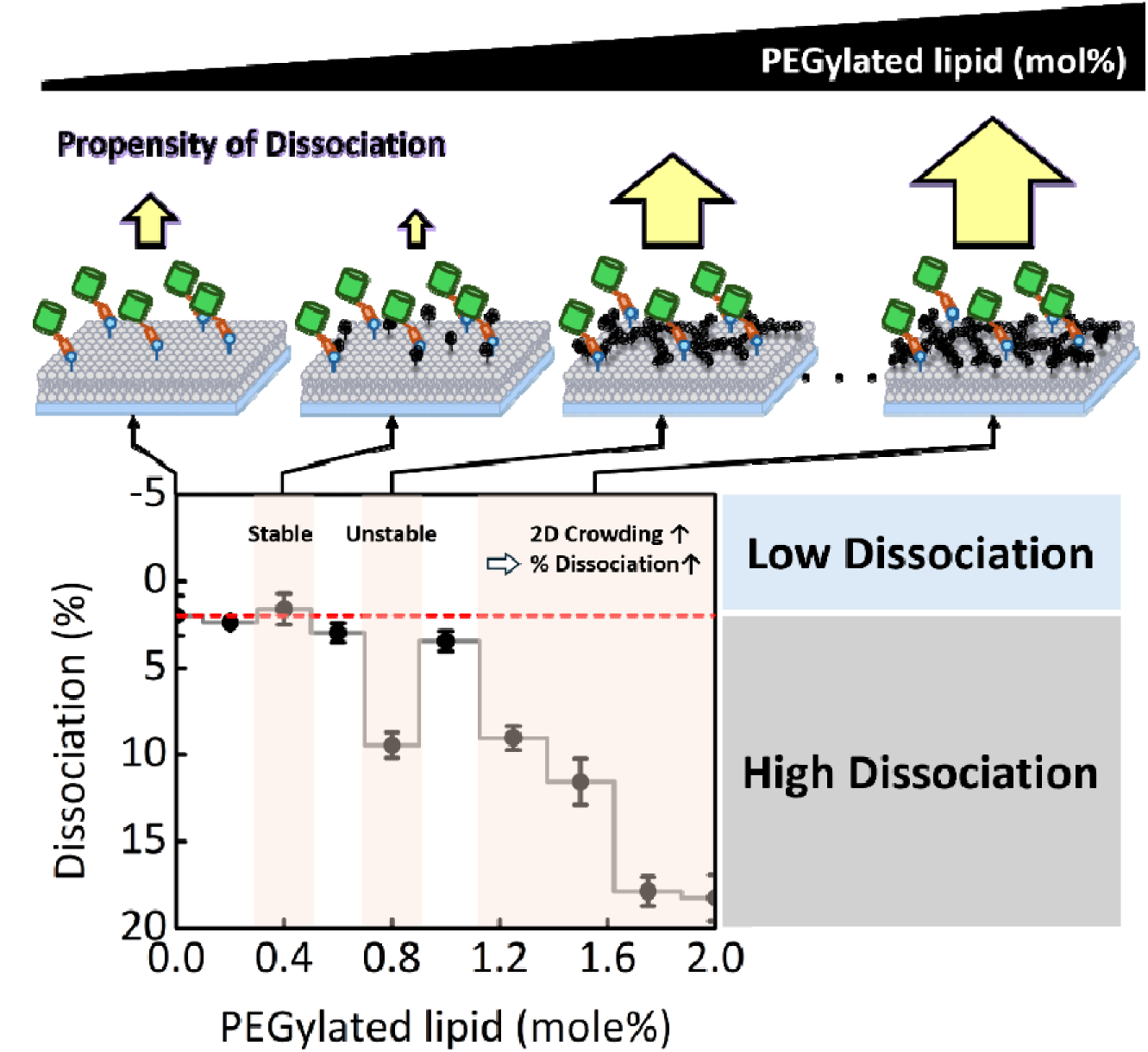
Surface-crowding-dependent dissociation of membrane-bound mNeonGreen on supported lipid bilayers. Dissociation of recruited mNeonGreen exhibits a nonmonotonic dependence on the molar percentage of PEG5000-PE in the SLBs. Below 1.0 mol % PEG5000-PE, surface crowding alternates between inhibiting and promoting dissociation: dissociation is initially suppressed at 0.4 mol % PEG5000-PE, rises to a local maximum at 0.8 mol % PEG5000-PE corresponding to the onset of a conformational transition in the surface-tethered PEG chains, and returns at 1.0 mol % PEG5000-PE to a level comparable to that on uncrowded SLBs. Above 1.0 mol % PEG5000-PE, where the PEG layer becomes highly condensed, mNeonGreen dissociation increases progressively with increasing PEG5000-PE content.

Next, we investigated how 3D bulk crowding modulates molecular recruitment to the membrane under both reversible His-tag/Ni-NTA coordination and irreversible thiol–maleimide conjugation. For the reversible His-tag system, we used His -tagged eGFP as a fluorescent reporter in the presence of free bulk crowders—poly(ethylene glycol) (PEG), dextran (DEX), and bovine serum albumin (BSA)—across varying concentrations (Figure 3). After incubating 50 nM eGFP with crowders of different types, molecular weights, and concentrations, we determined the membrane surface density (molecules/μm²) at *t* = 600 or 1200 s from TIRF fluorescence intensities using established calibration procedures as described in the our previous work and shown in Figure S1 (35, 36). These values were then normalized to the surface density measured in the absence of crowders to obtain relative densities.

**Figure 3.**
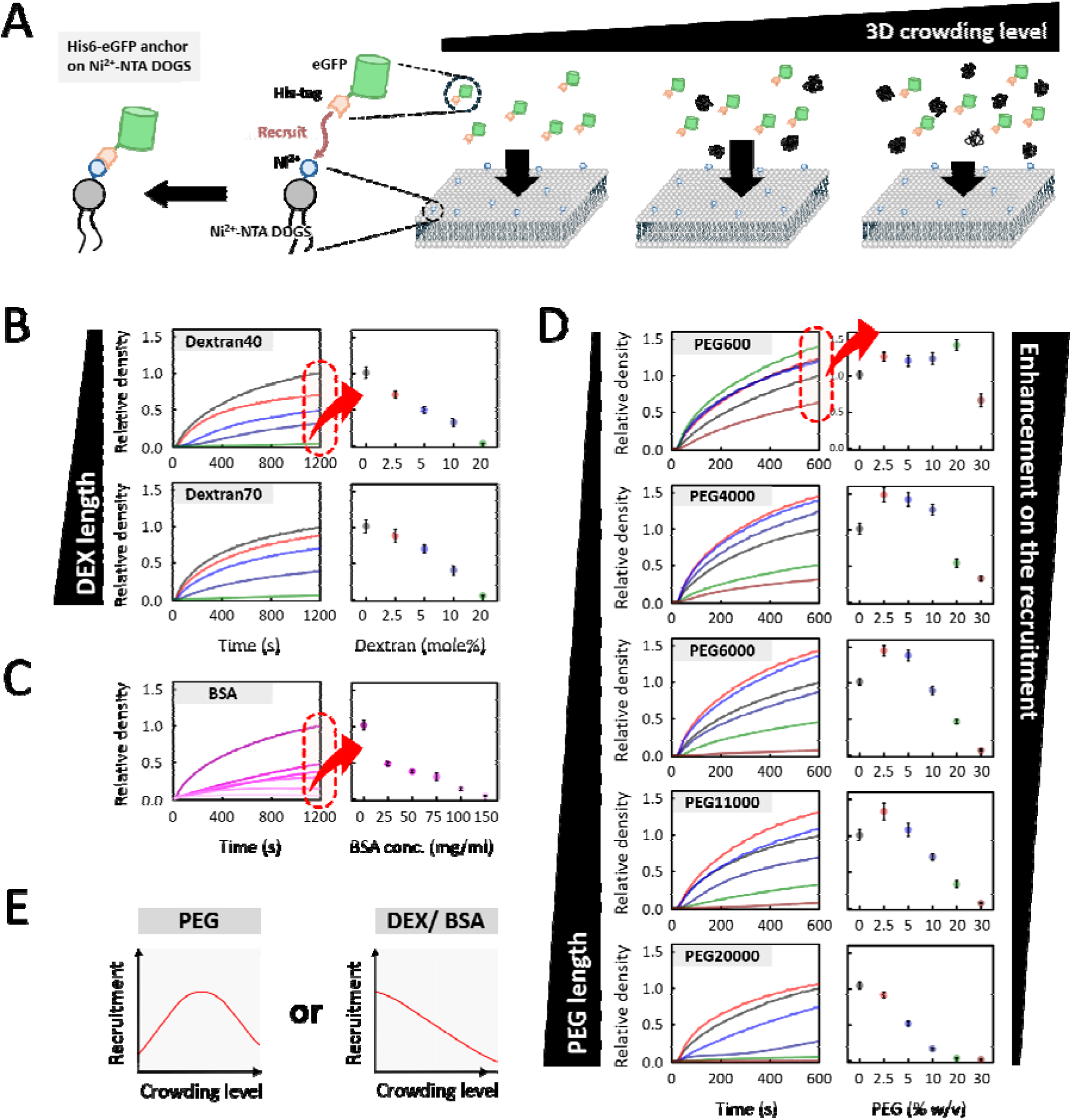
Reversible protein recruitment to SLBs under 3D bulk crowding. (A) Schematic illustration of the reversible recruitment of His -tagged mNeonGreen via His-tag/Ni-NTA coordination in the presence of free macromolecular crowders at varying concentrations in the bulk solution. (B–D) Time-resolved surface density profiles of membrane-bound mNeonGreen (left) and corresponding endpoint relative surface densities normalized to the uncrowded condition (right) in the presence of (B) dextran (dextran 40 and dextran 70; DEX), (C) bovine serum albumin (BSA), and (D) poly(ethylene glycol) (PEG600, PEG4000, PEG6000, PEG11000, and PEG20000). (E) Schematic summary of membrane recruitment trends as a function of crowding level across different crowding agents, illustrating monotonic suppression by DEX and BSA versus biphasic, molecular-weight-dependent modulation by PEG. Endpoint densities in (B–D) were determined at *t* = 600 or 1200 s using 50 nM protein.

Whereas DEX and BSA monotonically suppressed membrane recruitment, bulk PEG exhibited a striking biphasic effect, enhancing recruitment at lower concentrations before inhibiting it at higher concentrations. Moreover, this enhancement depended strongly on the molecular weight of PEG. Smaller PEG crowders such as PEG600 promoted stronger recruitment enhancement over a broader concentration range, transitioning to inhibition only at 30% PEG600. In contrast, PEG20000 enhanced recruitment only within a narrow concentration window (∼2.5%) and inhibited recruitment across a wide range from 5% to 30%, severely suppressing membrane binding at 30% PEG20000 (relative eGFP density = 0.04). In addition to bulk-crowder-mediated recruitment, we also examined mNeonGreen dissociation (Figure S2) and found that it was independent of the crowders in the bulk solution.

We next investigated irreversible membrane recruitment mediated by thiol–maleimide conjugation using mCherry engineered with a C-terminal cysteine residue. In these experiments, BSA was excluded because its native cysteine residues could compete with mCherry for maleimide coupling under reducing buffer conditions and interfere with the reaction. Specifically, mCherry was mixed with free PEG or DEX crowders in bulk solution and incubated with SLBs containing 4 mol % MCC-PE for 3 hours, after which the surface density of membrane-bound mCherry was quantified via TIRF microscopy as described above (Figure S1). Surprisingly, 3D bulk crowding dramatically enhanced irreversible recruitment to the membrane by approximately three orders of magnitude across crowders of different chemical identities and molecular weights. For PEG crowders, this enhancement reached a distinct maximum at a PEG concentration that depended on the polymer molecular weight. In contrast, for DEX crowders, recruitment enhancement increased monotonically with increasing DEX concentration up to its solubility limit.

### Regulation of SOScat Membrane Recruitment by 2D Surface Crowding and Crowder Condensation

To test whether these crowding effects extend to a physiologically relevant signaling pathway, we examined the membrane recruitment of the catalytic domain of Son of Sevenless (SOScat) by GDP-bound Ras (37). Following previously established protocols (38), we covalently anchored Ras engineered with a single C-terminal cysteine onto SLBs containing 3 mol % MCC-PE via thiol–maleimide conjugation and verified SOS-catalyzed nucleotide exchange from GDP-bound to GTP-bound Ras using Cy5-labeled GDP (Cy5-GDP) as a fluorescent probe (Figure S3). To introduce controlled levels of 2D surface crowding, PEG5000-PE was incorporated into the SLBs at 0–1.5 mol %. Alexa Fluor 488-labeled SOScat (30-210 nM) was then incubated with these SLBs for 2 min, after which the surface density of membrane-bound SOScat was quantified from TIRF fluorescence intensities using the calibration procedures described above.

To explore how higher crowding regimes affect protein recruitment, we extended the PEG5000-PE composition into the range that drives condensation of the surface-tethered PEG crowders. At lower crowding levels, Ras-mediated recruitment of SOScat was suppressed by PEG5000-PE relative to uncrowded SLBs (Figure 5), consistent with the inhibitory trends observed for the model proteins in Figure 1. However, once the PEG5000-PE content exceeded 0.75 mol %, triggering a crowding-driven phase transition and condensation of the PEG chains as reported in our previous study (36), SOScat recruitment to the membrane increased markedly even in the absence of Ras. Moreover, the lateral distribution of membrane-bound SOScat became spatially heterogeneous, mirroring the pattern of PEG condensates observed on the bilayer in our earlier work (also see Figure S4). Specifically, PEG condensation enriched SOScat on the membrane, yielding a ∼3-fold higher surface density within condensed regions compared to surrounding non-condensed areas. These results suggest that surface PEG condensates can serve as nonspecific hubs for recruiting cytosolic proteins to the membrane. Furthermore, once PEG condensation was triggered on the SLBs, cooperative interactions between SOScat and the condensed PEG layer substantially reduced the lateral mobility of membrane-bound SOScat, as evidenced by its slow fluorescence recovery (Figure S5).

**Figure 4.**
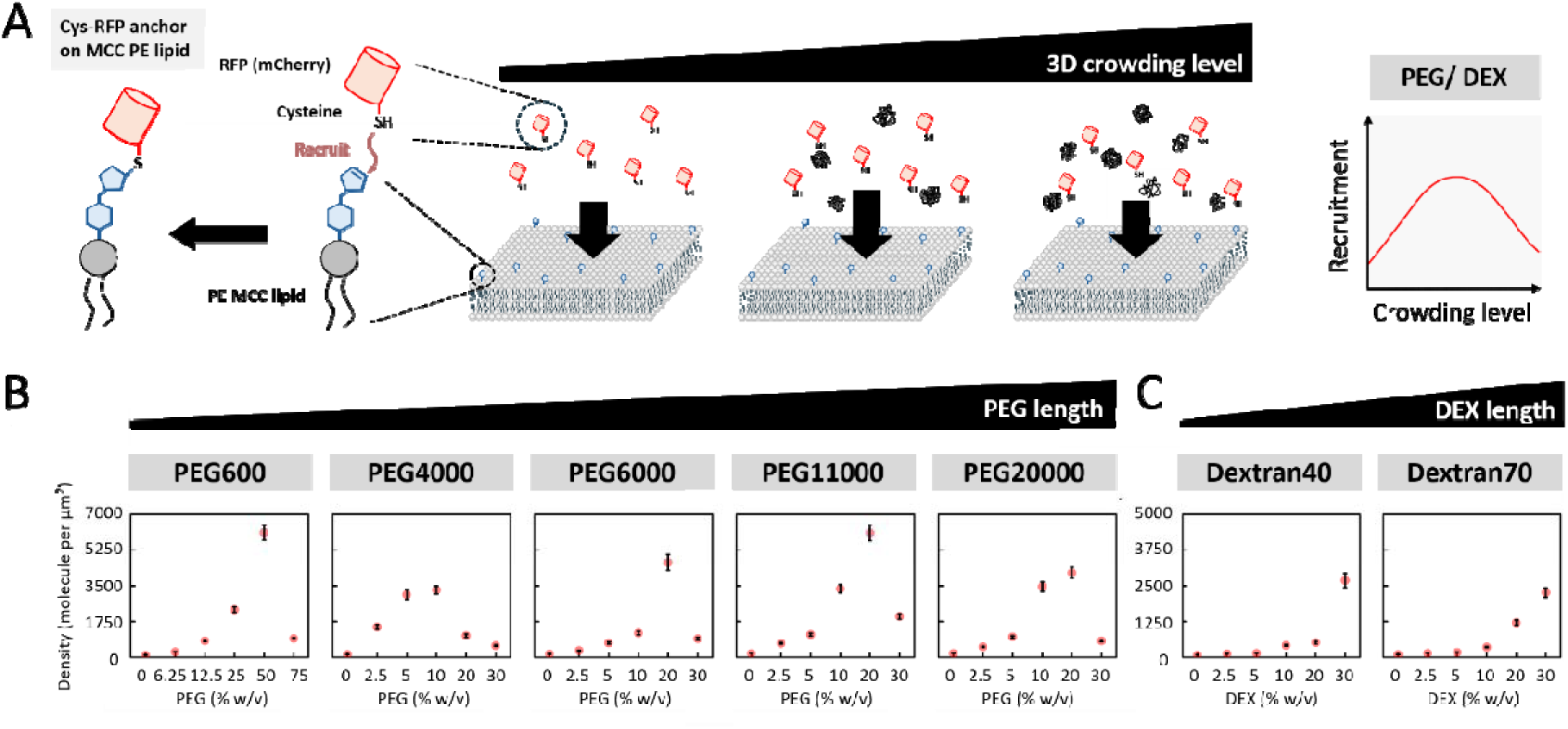
Irreversible protein recruitment to SLBs under 3D bulk crowding. (A) Schematic illustration of the irreversible covalent recruitment of mCherry bearing a C-terminal cysteine via thiol–maleimide conjugation in the presence of free macromolecular crowders at varying concentrations in the bulk solution (left) and schematic summary of membrane recruitment trends as a function of crowding level across different crowders, highlighting strong, molecular-weight-dependent enhancement (right). (B, C) Surface densities of membrane-bound mCherry on SLBs containing 4 mol % MCC-PE after 3 hours incubation in the presence of (B) poly(ethylene glycol) (PEG600, PEG4000, PEG6000, PEG11000, and PEG20000) and (C) dextran (dextran 40 and dextran 70, denoted as DEX). Across both crowder types, 3D bulk crowding enhances irreversible membrane recruitment by approximately three orders of magnitude. Specifically, this enhancement reaches a molecular-weight-dependent maximum for PEG crowders (B) and increases monotonically up to the solubility limit for DEX crowders (C).

**Figure 5.**
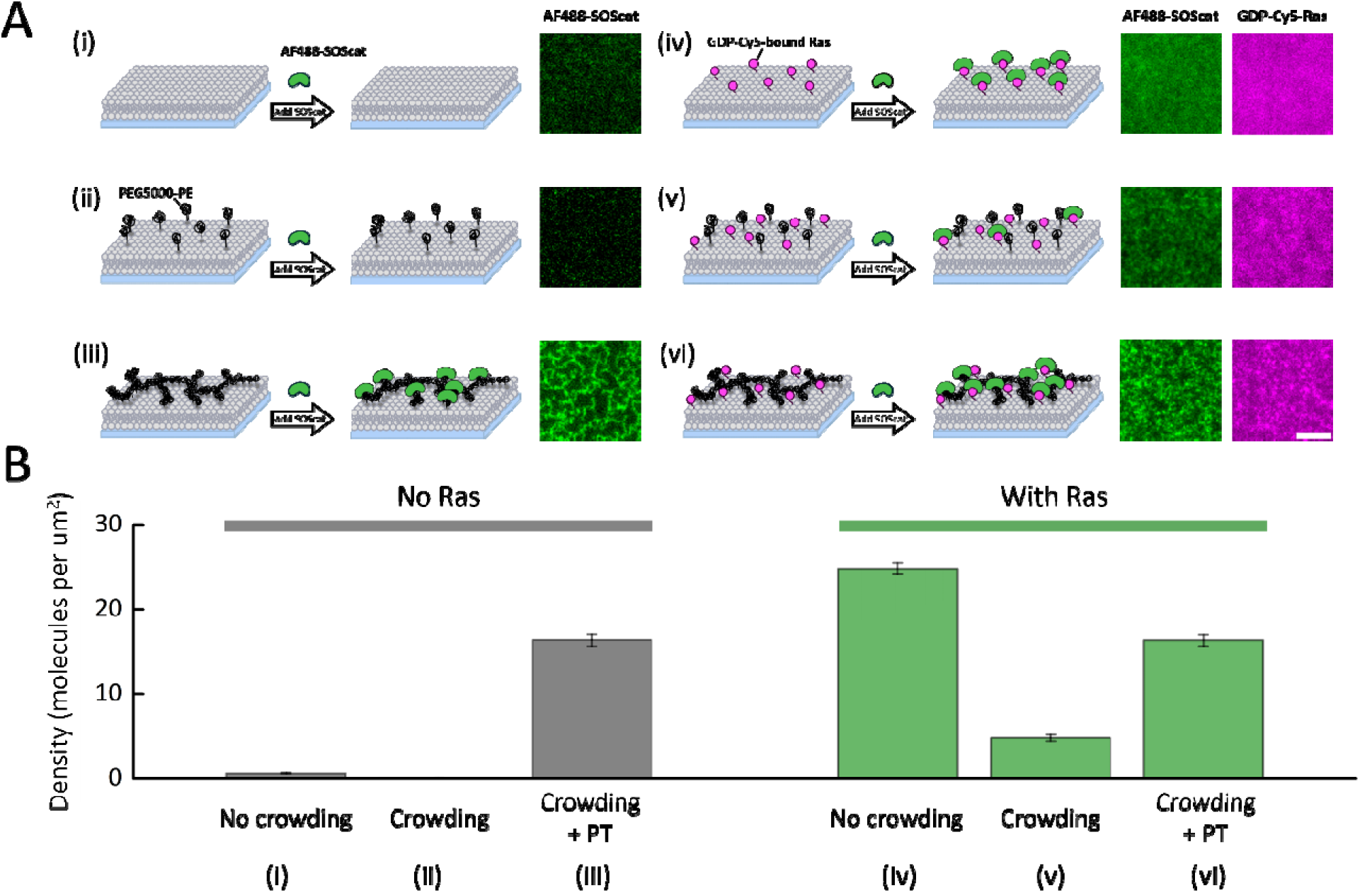
Recruitment of SOScat to SLBs under 2D surface crowding from PEG5000. (A) Schematic illustrations and representative TIRF images of Alexa Fluor 488-labeled SOScat and membrane-anchored Ras loaded with Cy5-labeled GDP (Cy5-GDP) across six surface conditions. (i) An uncrowded SLB without Ras shows no SOScat recruitment. (ii) An SLB containing homogeneously distributed PEG5000-PE without Ras likewise shows no SOScat recruitment. (iii) An SLB with a higher PEG5000-PE density (0.75 % PEG5000 PE in the lipid composition of SLBs) that drives PEG condensation shows SOScat recruitment onto PEG condensates in the absence of Ras, reaching a surface density 2.9-fold higher than that in surrounding non-condensed regions (see Figure S4 for the analysis of density and colocalization of SOScat and PEG condensates). (iv) An uncrowded SLB with anchored Ras-GDP shows homogeneous SOScat recruitment accompanied by Cy5-GDP decay due to SOScat-catalyzed nucleotide exchange (Figure S3). (v) An SLB containing anchored Ras-GDP and homogeneously distributed PEG5000-PE shows homogeneous SOScat recruitment accompanied by accelerated Cy5-GDP decay (Figure 9). (vi) An SLB containing anchored Ras-GDP and crowding-induced PEG5000-PE condensates (0.75 % PEG5000 PE in the lipid composition of SLBs) shows inhomogeneous SOScat recruitment. The corresponding modulated Cy5-GDP decay is shown in Figure 10. (B) Quantitative analysis of membrane-bound SOScat surface density (molecules/μm²) across the tested conditions, where “PT” denotes the crowding-driven phase transition of PEG5000-PE. Comparison across conditions demonstrates that surface PEG condensates recruit SOScat even in the absence of Ras, indicating that they can serve as nonspecific hubs for recruiting cytosolic proteins to the membrane.

To further investigate how surface crowders transition from inhibiting bulk protein recruitment to acting as nonspecific recruiting hubs for SOScat, we replaced flexible PEG5000-PE polymers with membrane-anchored mCherry as a biologically relevant, compact protein crowder (Figure 6). At lower surface densities, membrane-anchored mCherry initially mirrored PEG5000-PE by inhibiting Ras-mediated SOScat recruitment relative to uncrowded SLBs. Surprisingly, once crowding drove mCherry into condensation, it exhibited behavior markedly distinct from that of PEG5000-PE in Figure 5. As mCherry density increased, a crowding-driven phase transition of mCherry enhanced SOScat recruitment by 3-fold specifically within mCherry-deficient regions (also see Figure S6). Unlike the PEG5000-PE system, however, this enhancement required the presence of membrane-anchored Ras. These findings demonstrate that crowding-driven condensation of structurally distinct crowders regulates cytosolic protein recruitment through different mechanisms, as further examined in the Discussion. Nevertheless, similar to the PEG5000-PE system, SOScat recruited under mCherry-condensed conditions exhibited low lateral mobility comparable to that of membrane-anchored mCherry (Figure S7).

**Figure 6.**
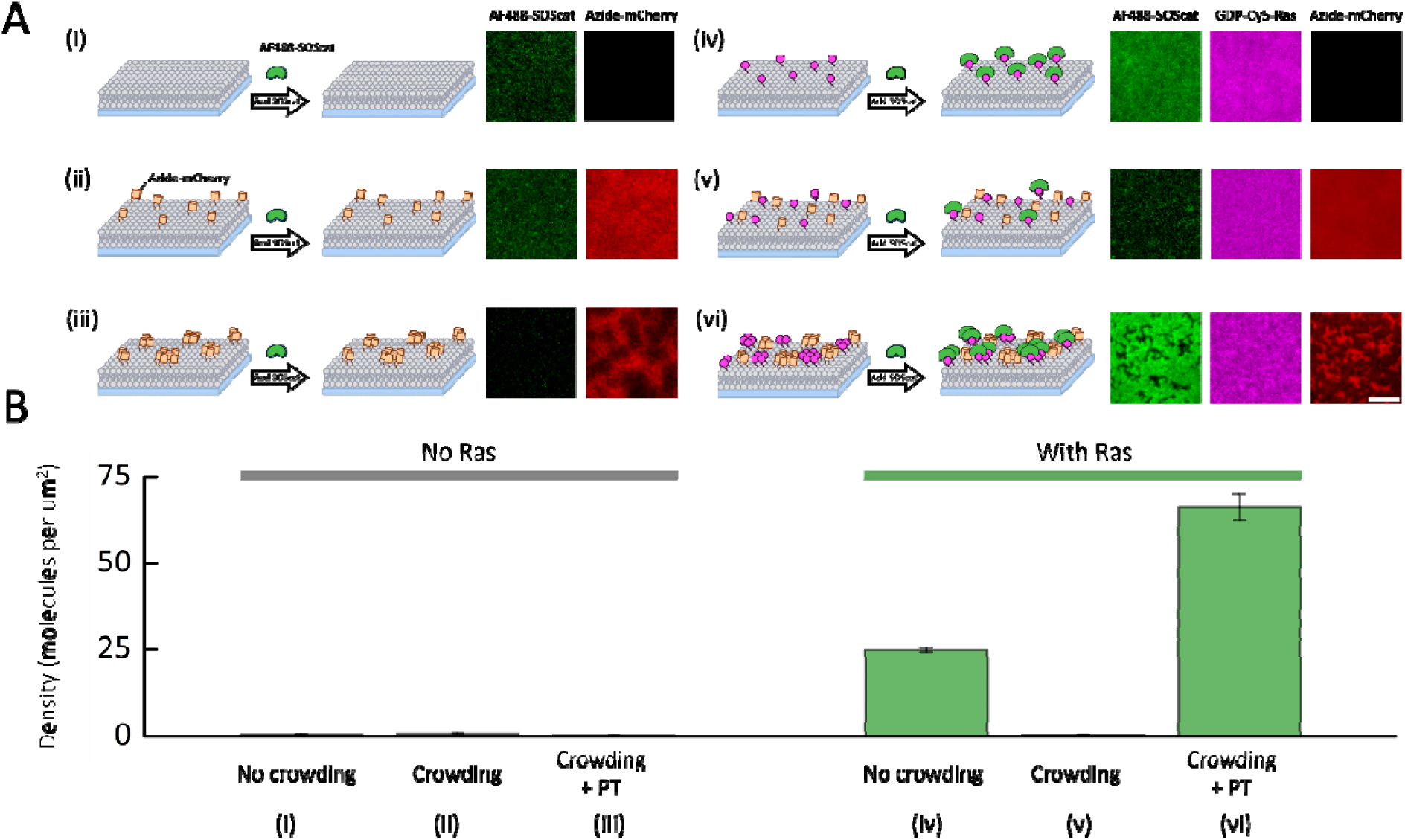
Recruitment of SOScat to SLBs under 2D surface crowding by membrane-anchored mCherry. (A) Schematic illustrations and representative TIRF images of Alexa Fluor 488-labeled SOScat, membrane-anchored Ras loaded with Cy5-labeled GDP (Cy5-GDP), and membrane-anchored mCherry as a surface crowder across six surface conditions. (i) An uncrowded SLB without Ras shows no SOScat recruitment. (ii) An SLB containing homogeneously distributed mCherry without Ras likewise shows no SOScat recruitment. (iii) An SLB with a higher mCherry density that drives mCherry condensation shows no SOScat recruitment in the absence of Ras. (iv) An uncrowded SLB with anchored Ras-GDP shows homogeneous SOScat recruitment accompanied by Cy5-GDP decay due to SOScat-catalyzed nucleotide exchange (Figure S3). (v) An SLB containing anchored Ras-GDP and homogeneously distributed mCherry shows homogeneous SOScat recruitment accompanied by accelerated Cy5-GDP decay (Figure 9). (vi) An SLB containing anchored Ras-GDP and crowding-induced mCherry condensates shows spatially heterogeneous SOScat recruitment complementary to the mCherry-rich domains, accompanied by modulated Cy5-GDP decay (Figure 10). (B) Quantitative analysis of membrane-bound SOScat surface density (molecules/μm²) across the tested conditions, where “PT” denotes the crowding-driven phase transition of mCherry. Comparison across conditions demonstrates that surface mCherry condensates promote Ras-dependent SOScat recruitment in a manner distinct from PEG5000-PE condensates, indicating that crowding-driven condensation of structurally distinct crowders regulates cytosolic protein recruitment through different mechanisms.

### Acceleration of Interfacial Enzymatic Reactions by 2D Surface Crowding

Beyond interfacial trafficking across dimensions, specifically protein recruitment and dissociation between the 3D bulk solution and the 2D membrane, we further investigated how 2D surface crowding regulates enzymatic reactions occurring directly at the membrane interface. To compare processes that involve covalent bond cleavage with those that do not, we reconstituted two mechanistically distinct enzymatic reactions on SLBs: Tobacco Etch Virus (TEV) proteolysis and SOScat-catalyzed nucleotide exchange of Ras (Figure 7). Whether macromolecular crowding accelerates or decelerates membrane-associated reactions remains an open question, as previous studies have reported both trends (39–42). Here, we systematically examined how 2D crowding originating from the lipid membrane modulates enzymatic kinetics across a broad crowding regime.

**Figure 7.**
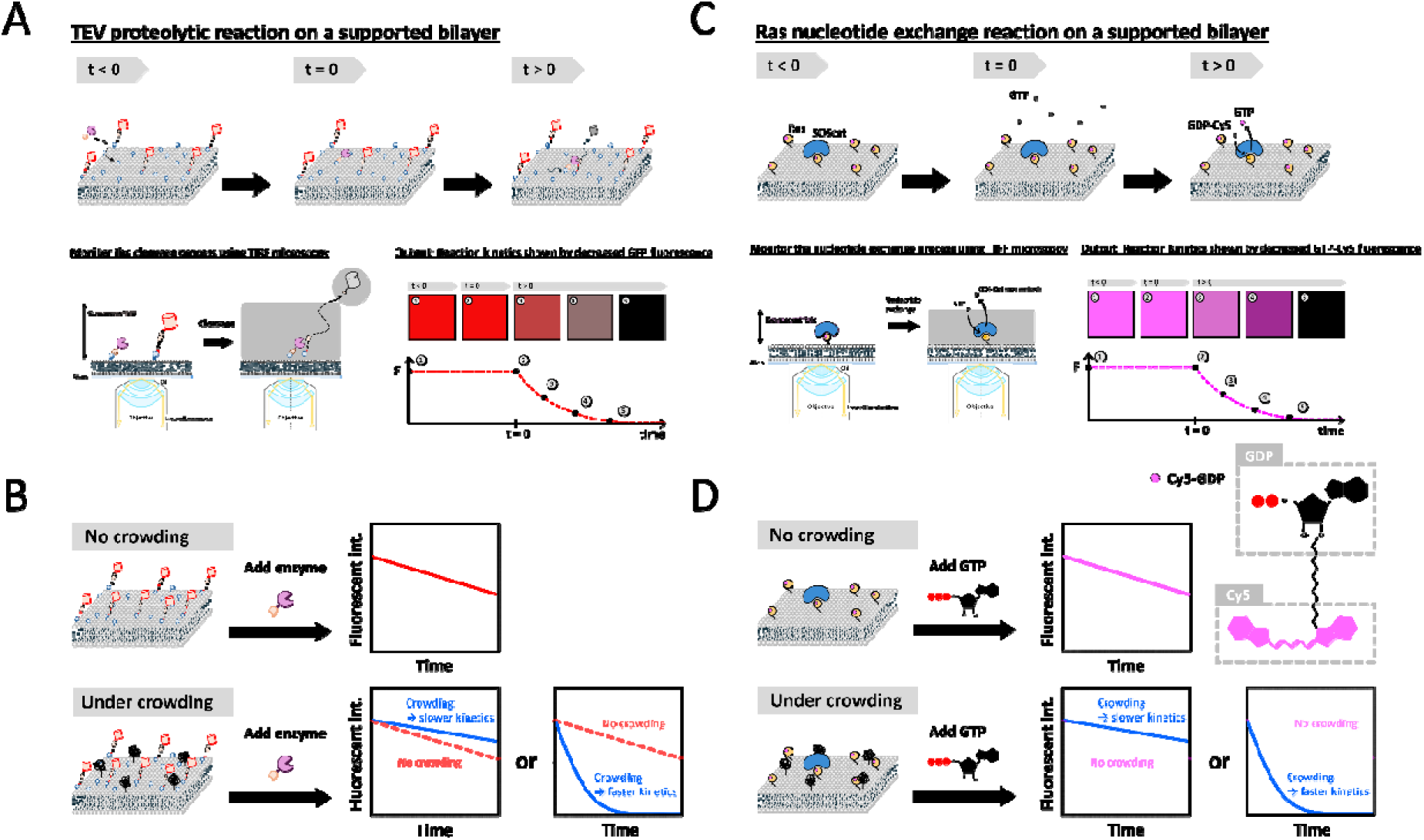
Enzymatic reaction kinetics on SLBs under 2D surface crowding. Schematic illustration of kinetic measurements for two mechanistically distinct enzymatic reactions reconstituted on SLBs: Tobacco Etch Virus (TEV) proteolysis, which involves covalent bond cleavage, and SOScat-catalyzed nucleotide exchange of Ras, which proceeds without covalent bond cleavage. This comparative platform probes whether 2D crowding originating from the lipid membrane accelerates or decelerates interfacial enzymatic kinetics across a broad crowding regime.

We first evaluated the reconstituted TEV proteolytic reaction on SLBs, prepared as reported in our previous studies (35) and summarized in Figure 7. After incorporating PEG5000-PE into the SLBs as a 2D surface crowder, we added TEV protease to initiate proteolysis and compared the resulting kinetics with those measured under identical uncrowded conditions (Figure 8). In these kinetic traces, red curves correspond to reactions under varying levels of PEG5000-PE crowding, whereas black curves represent the uncrowded controls. These measurements clearly demonstrated that 2D surface crowding accelerated proteolytic cleavage on the membrane, yielding a higher average reaction rate.

**Figure 8.**
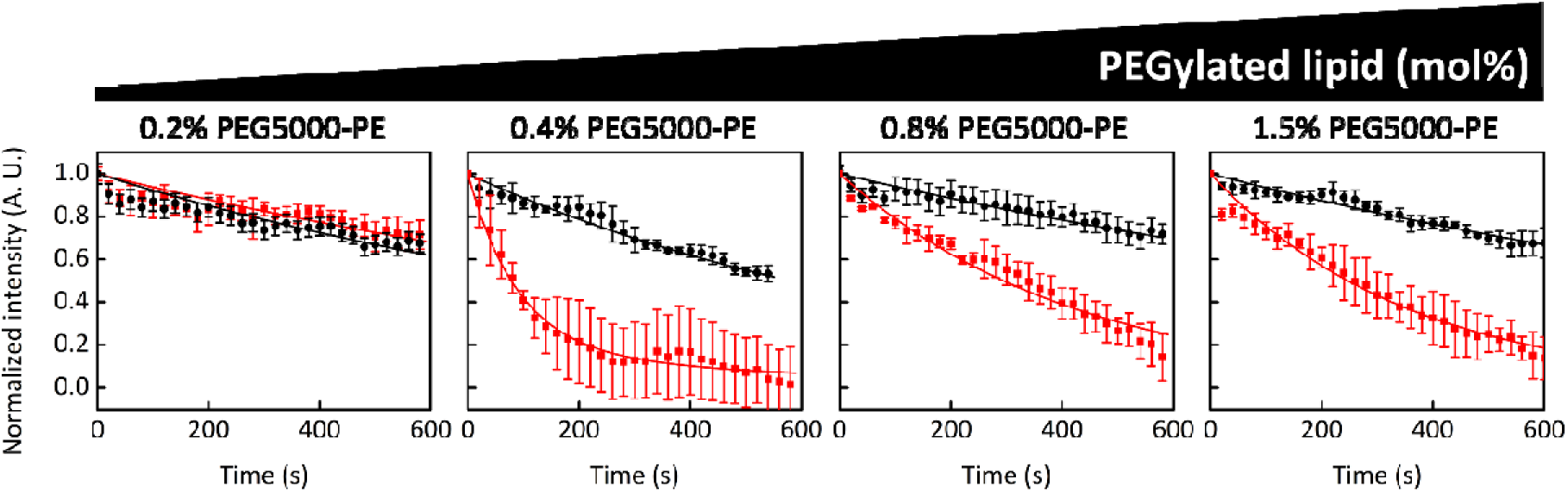
Kinetics of TEV proteolytic cleavage on SLBs under 2D surface crowding by PEG5000-PE. Kinetic traces of TEV proteolytic cleavage on SLBs containing varying molar percentages of PEG5000-PE (red curves) compared with uncrowded control SLBs (black curves). All traces are fit to single-exponential functions, and the resulting kinetic parameters are summarized in Table S1. Across the tested conditions, 2D surface crowding accelerates interfacial proteolytic cleavage, yielding a higher average reaction rate relative to uncrowded membranes.

Furthermore, we introduced free TEV peptide substrate into the bulk solution to examine how 2D surface crowding modulates competition from solution-phase reactions (Figure S8). Our results first showed that interaction of TEV protease with the soluble peptide substrate inhibited TEV recruitment to the membrane. For the membrane-bound proteolytic reaction, however, 2D surface crowding by PEG5000-PE shielded interfacial cleavage from bulk substrate competition, resulting in comparable reaction kinetics across varying concentrations of soluble peptide substrate.

Turning to the noncovalent enzymatic reaction, we evaluated SOScat-catalyzed nucleotide exchange of Ras on SLBs, reconstituted as described in previous studies (38). Here, PEG5000-PE and membrane-anchored mCherry were each examined independently as 2D surface crowders. Because our parallel work demonstrated that different membrane-anchoring chemistries for protein crowders such as mCherry yield distinct morphologies of crowding-driven condensates (36), we restricted these measurements to crowding regimes below the condensation threshold of each crowder. Across all tested crowding levels, nucleotide exchange proceeded with faster kinetics than under uncrowded conditions (Figure 9). Moreover, increasing the degree of 2D surface crowding further accelerated the reaction kinetics.

**Figure 9.**
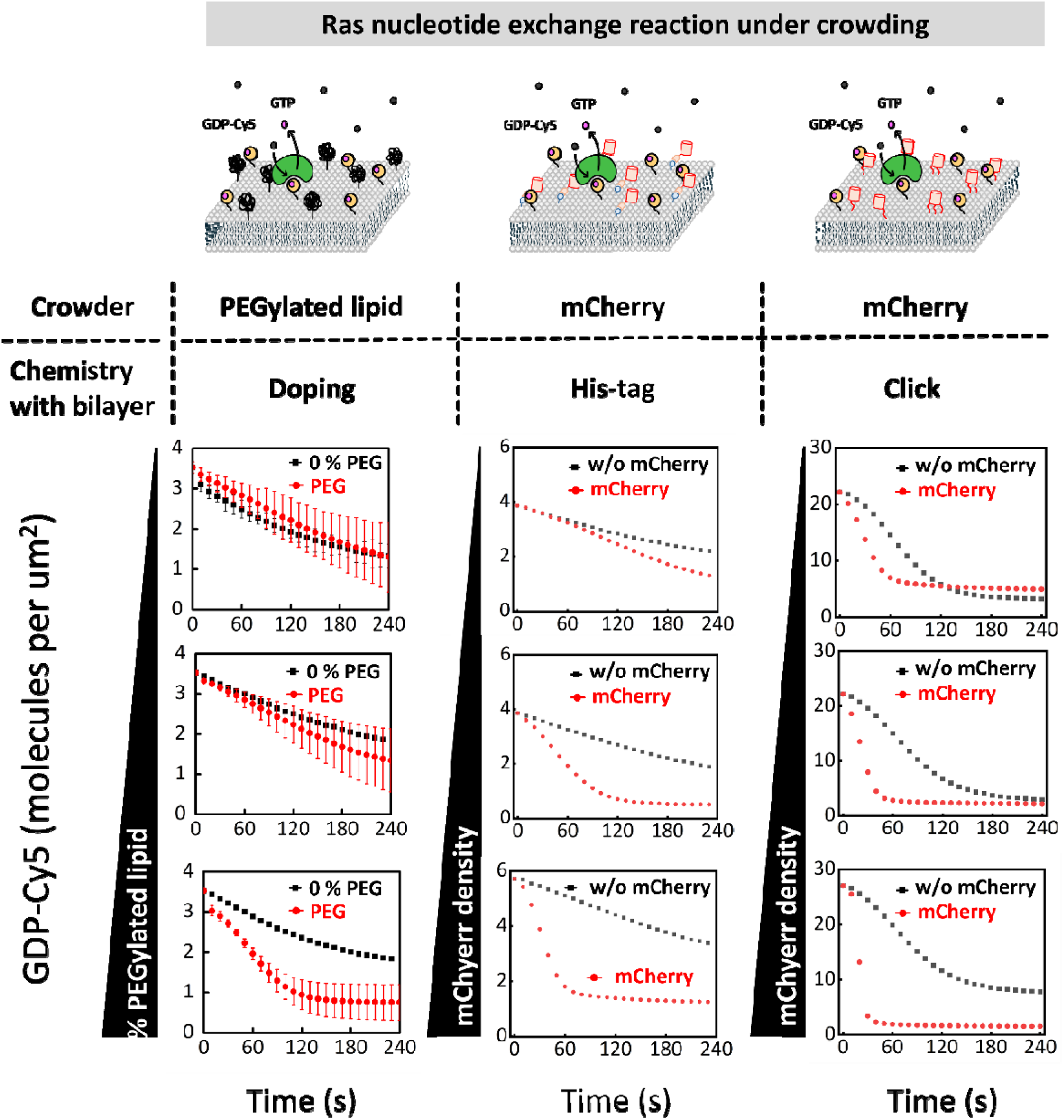
Kinetics of SOScat-catalyzed nucleotide exchange of Ras on SLBs under 2D surface crowding by PEG5000-PE and membrane-anchored mCherry. Comparison of Ras nucleotide exchange kinetics on SLBs crowded with PEG5000-PE (0.2, 0.4, 0.8 %) or membrane-anchored mCherry (126, 938, 4918 molecules/μm^2^ for His-tag chemistry and 1496, 6693, 8839 molecules/μm^2^ for click chemistry) below their respective condensation thresholds. For membrane-anchored mCherry, two distinct anchoring strategies, single-site anchoring via His-tag/Ni-NTA coordination and multisite anchoring via click chemistry, are compared because the number of membrane anchoring sites alters the morphology of crowding-driven condensates (36). Across all tested crowding levels, nucleotide exchange proceeds faster than under uncrowded conditions, and increasing the degree of 2D surface crowding further accelerates the reaction. The resulting kinetic parameters are summarized in Table S2.

### Arrest of Ras Nucleotide Exchange Kinetics by Crowding-Driven Surface Condensation

Extending our analysis beyond homogeneous crowding regimes, we further investigated how crowder condensation on SLBs regulates the kinetics of Ras nucleotide exchange at the membrane interface. Because crowding-driven condensation immobilizes membrane-anchored mCherry, these mCherry condensates shielded Ras within condensed regions from interacting with SOScat. As shown in Figure 6, the lateral distribution of Ras remained homogeneous across the SLB and was unperturbed by mCherry condensation. In contrast, SOScat recruitment was restricted to mCherry-deficient regions, enriching SOScat outside the mCherry condensates where accessible Ras accounted for the initial decay of Ras-GDP in Figure 10. Fluorescence recovery after photobleaching (FRAP) measurements revealed that membrane-bound SOScat became immobile upon recruitment, suggesting that SOScat likely underwent condensation on the membrane. Specifically, lateral crowding exerted by condensed mCherry drove SOScat condensation on the SLB, yielding an immobilized layer composed of coexisting mCherry and SOScat domains. Previous studies have established that SOScat recruited by Ras can persist on the membrane for seconds to minutes as a Ras–SOScat complex (37, 38, 43). Saturation of these stable Ras–SOScat complexes within the mCherry-deficient regions prevented further nucleotide exchange. Consequently, unlike the complete Ras-GDP decay curves observed below the condensation threshold (Figure 9), the kinetic trace under mCherry-condensed conditions plateaued within a few seconds in Figure 10.

**Figure 10.**
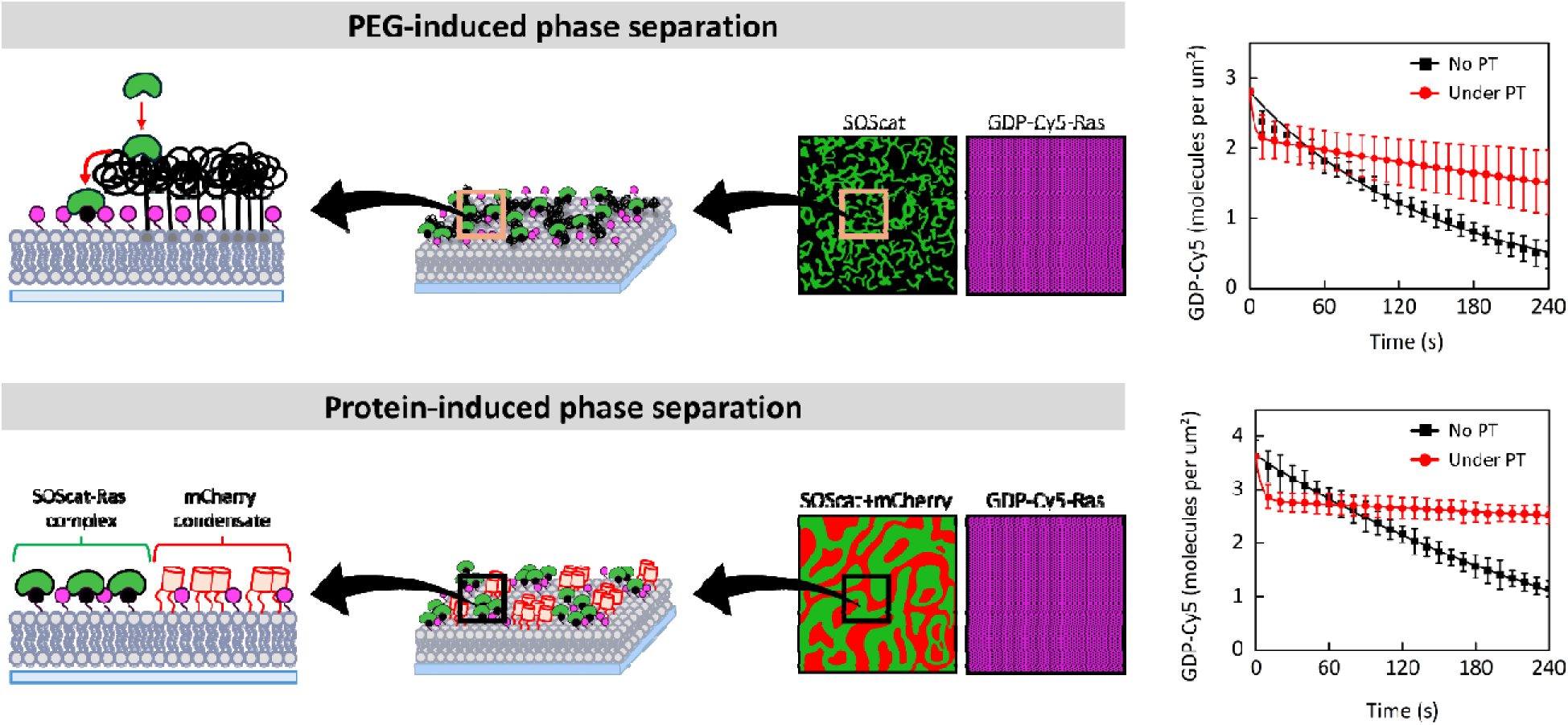
Kinetics of SOScat-catalyzed nucleotide exchange of Ras on SLBs under crowding-driven condensation of PEG5000-PE and membrane-anchored mCherry. Kinetic traces of Ras-GDP decay on SLBs containing crowding-induced PEG5000-PE or membrane-anchored mCherry condensates, corresponding to condition (vi) in Figures 5 and 6. Unlike the complete Ras-GDP decay observed below the condensation thresholds (Figure 9), the kinetic traces under both condensed conditions plateau within a few seconds. Under mCherry condensation, accessible Ras within mCherry-deficient regions drives rapid initial nucleotide exchange before immobilization and saturation of stable Ras–SOScat complexes prevent further turnover. Similarly, under PEG5000-PE condensation, immobilization of Ras–SOScat complexes formed at the periphery of PEG condensates halts further enzymatic turnover, accounting for the rapid kinetic plateau.

Similarly, Ras nucleotide exchange in the presence of crowding-driven PEG5000-PE condensates exhibited kinetic traces in which Ras-GDP decay plateaued within a few seconds. Under this condition, the phase transition of PEG5000-PE confined membrane-anchored Ras among the PEG condensates. As these condensates facilitated SOScat recruitment, SOScat and Ras formed stable Ras–SOScat complexes at the periphery of the condensates. Because both proteins were immobilized in this state, further enzymatic turnover was arrested, accounting for the rapid kinetic plateau.

### Suppression of Membrane Recruitment and Collision-Driven Proteolysis on Live-Cell Membranes

Finally, to evaluate how crowding jointly affects protein recruitment and interfacial enzymatic turnover in living systems, we compared reconstituted TEV proteolytic kinetics on uncrowded giant unilamellar vesicles (GUVs) with those on live-cell membranes functionalized via nanodisc-mediated delivery (refs), as illustrated in Figure 11. GUVs were tethered onto SLBs via biotin–streptavidin interactions to serve as an uncrowded, cell-sized model membrane (Experimental Section). To assemble the membrane-bound substrate, mCherry engineered with an N-terminal His-tag followed by a TEV cleavage site was anchored onto the GUV membrane, where mCherry dissociation upon proteolytic cleavage served as the kinetic readout. TEV protease bearing an N-terminal His-tag was then added to the bulk solution to initiate the interfacial reaction following membrane recruitment via His-tag/Ni-NTA coordination. Compared with live-cell membranes, uncrowded GUV membranes exhibited faster cleavage kinetics even at TEV protease concentrations (50–200 nM) at least an order of magnitude lower than those (2–10 μM) required to trigger proteolysis on living cells.

**Figure 11.**
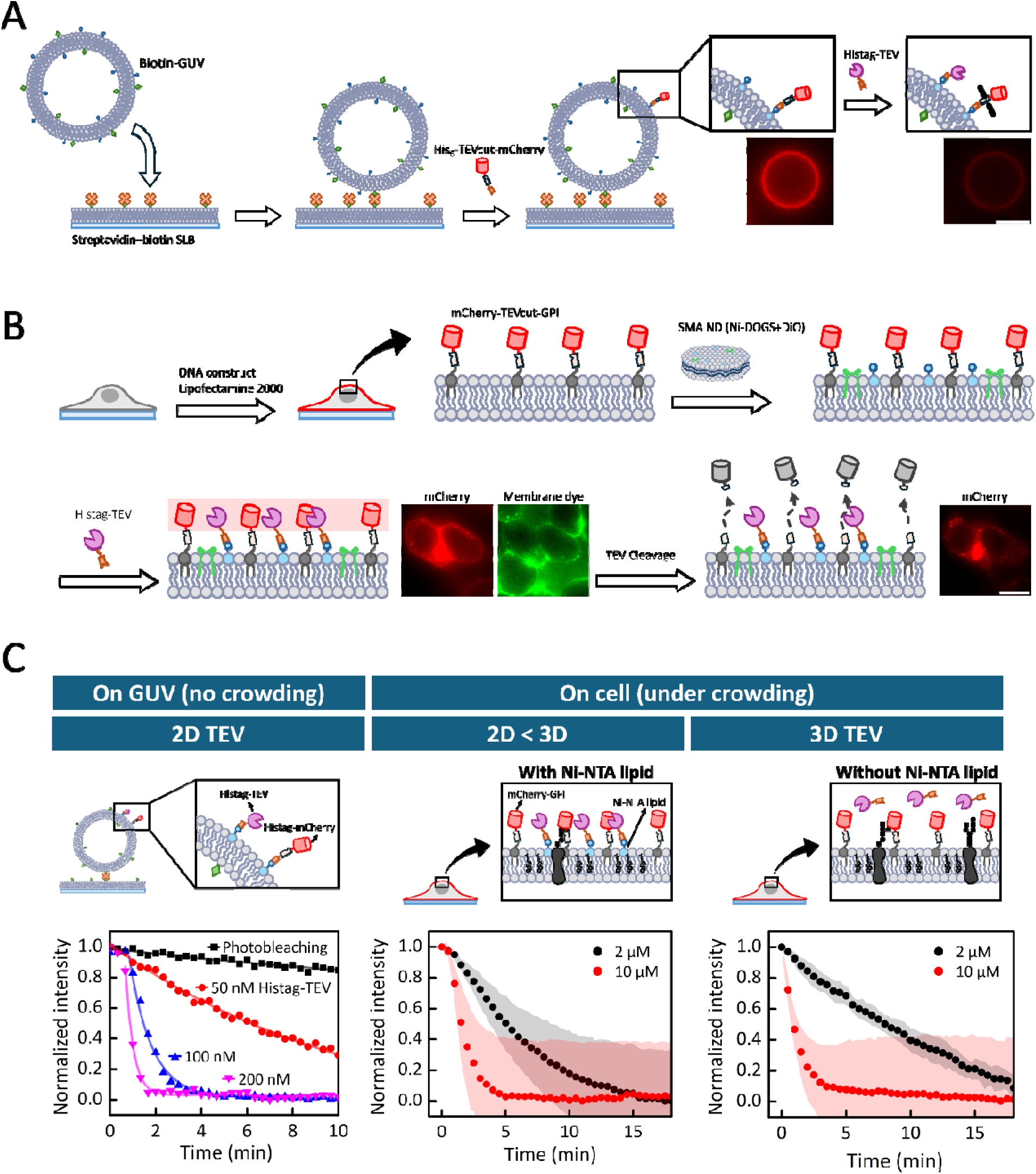
Kinetics of TEV proteolytic cleavage on uncrowded GUVs and live-cell membranes. (A) Schematic illustration of reconstituted TEV proteolysis on uncrowded giant unilamellar vesicles (GUVs). GUVs are tethered onto SLBs via biotin–streptavidin interactions to serve as an uncrowded, cell-sized model membrane. An mCherry substrate engineered with an N-terminal His-tag followed by a TEV cleavage site is anchored onto the GUV membrane, where mCherry dissociation upon cleavage provides the kinetic readout following membrane recruitment of N-terminally His-tagged TEV protease via His-tag/Ni-NTA coordination. (B) Schematic illustration of TEV proteolysis on live-cell membranes. An mCherry construct bearing a TEV cleavage site is localized to the plasma membrane via a glycosylphosphatidylinositol (GPI) anchor through transient transfection. (C) Kinetic traces of TEV proteolytic cleavage across varying TEV protease concentrations on uncrowded GUVs (left), live cells with nanodisc-delivered Ni-NTA lipids (middle), and live cells without membrane tethering for TEV protease (right). For the live-cell experiments, two enzyme-introduction strategies are compared. In the first strategy (middle), Ni-NTA lipids are incorporated into the plasma membrane via nanodisc-mediated lipid delivery (refs) to enable direct recruitment of His-tagged TEV protease through His-tag/Ni-NTA coordination. In the second strategy (right), TEV protease is added to the imaging buffer without membrane tethering, such that substrate cleavage occurs solely through direct collisions with the cell surface. Uncrowded GUVs exhibit faster cleavage kinetics at enzyme concentrations (50– 200 nM) at least an order of magnitude lower than those (2–10 μM) required to trigger observable cleavage on live-cell membranes, where both enzyme-introduction strategies yield comparable kinetics.

To examine proteolytic kinetics on live-cell membranes, we anchored the mCherry substrate onto the plasma membrane and compared two distinct strategies for introducing TEV protease. Specifically, an mCherry construct bearing a TEV cleavage site was localized to the cell surface via a glycosylphosphatidylinositol (GPI) anchor through transient transfection of the corresponding DNA plasmid (Figure 11). In the first strategy, Ni-NTA lipids were incorporated into the plasma membrane via nanodisc-mediated lipid delivery as previously described (refs), enabling direct recruitment of His-tagged TEV protease through His-tag/Ni-NTA coordination. In the second strategy, TEV protease was added to the imaging buffer without membrane tethering, such that cleavage of the membrane-bound mCherry substrate occurred solely through direct collisions with the cell surface (Figure 11C, right). Surprisingly, both strategies yielded comparable proteolytic cleavage kinetics, and observable cleavage occurred only when the TEV protease concentration was increased to the micromolar range. This similarity suggests that direct collision of solution-phase enzyme with the cell surface is the primary mechanism driving interfacial substrate cleavage on living cells. Consistent with our earlier *in vitro* reconstitution results, native cell-surface crowding likely suppresses His-tagged enzyme recruitment to Ni-NTA lipids while accelerating the dissociation of any recruited enzyme.

## Discussion

### Modulation of Membrane Recruitment and Dissociation by 2D Surface Crowding

Membrane-associated enzymatic reactions are strongly modulated by reduced dimensionality (35). It is also well established that the native cell membrane surface is densely crowded and cannot be adequately described by the classic fluid-mosaic model (44). Beyond the 3D bulk environment, 2D crowding at the membrane interface introduces distinct physical properties, yet how this crowding governs surface reaction kinetics remains poorly understood. In 3D homogeneous aqueous solutions, macromolecular crowding directly modulates reaction kinetics and can further drive phase transitions of solvated proteins (refs). Unlike 3D homogeneous systems, however, crowding regulation of interfacial kinetics is not limited to reactions embedded within the bilayer plane. Instead, these processes can be divided into reactions perpendicular to the membrane and those parallel to the membrane.

Processes perpendicular to the membrane primarily involve interfacial protein recruitment and dissociation, and membrane recruitment can be evaluated across both reversible and irreversible binding mechanisms. As shown in Figure 1, recruitment for both pathways decreased linearly with increasing PEG5000-PE molar percentage in the SLB composition. This linear decrease indicates that membrane-anchored macromolecular crowders directly shield the interface, yielding a corresponding reduction in the surface density of recruited fluorescent proteins.

In addition to membrane recruitment, our *in vitro* reconstituted system enabled direct interrogation of how 2D surface crowding modulates the dissociation of His-tagged mNeonGreen from SLBs (Figure 2). Given the confined membrane area and high local macromolecular concentration at the interface, 2D surface crowding below 1 mol % PEG5000-PE alternately inhibited and promoted mNeonGreen dissociation relative to uncrowded controls. This subtle modulation likely reflects close physical interactions between surface crowders and recruited proteins, which may explain why dissociation results vary across different studies. Above 1 mol % PEG5000-PE, once membrane-anchored PEG5000-PE underwent a crowding-driven phase transition previously reported for membrane-bound macromolecules (36), high surface crowding strongly promoted mNeonGreen dissociation. Taken together with the recruitment measurements, these findings establish a clear picture for 2D crowding originating from the membrane alone: high interfacial crowding inhibits protein recruitment and couples with membrane phase transitions to drive dissociation, offering an effective mechanism for locally regulating membrane protein density.

### 3D Crowding Differentially Regulates Reversible and Irreversible Membrane Recruitment

In parallel, we investigated how 3D crowding originating from the bulk solution mediates protein recruitment to the membrane. Screening several bulk crowders revealed that 3D crowding predominantly inhibited recruitment via reversible His-tag/Ni-NTA coordination (Figure 3). For PEG crowders, particularly lower-molecular-weight PEG, however, recruitment was promoted by nearly 40%. These opposing responses demonstrate that membrane recruitment directly reflects the interplay between steric shielding and excluded-volume effects exerted by bulk crowders.

More notably, parallel experiments using irreversible thiol–maleimide conjugation as the readout for 3D bulk crowding yielded a striking enhancement in membrane recruitment of approximately 3 orders of magnitude compared with uncrowded controls (Figure 4). To understand this marked difference between reversible His-tag/Ni-NTA coordination and irreversible maleimide chemistry, we examined whether bulk crowders induced dissociation of pre-bound mNeonGreen from SLBs. Previous studies have shown that multivalent coordination among multiple histidine residues and Ni-NTA headgroups stably anchors His-tagged proteins on SLBs for hours (45). When mNeonGreen was pre-anchored onto SLBs via His-tag/Ni-NTA coordination, adding crowders to the bulk solution failed to promote protein dissociation (Figure S1).

Instead, crowding effects during the interfacial binding reaction between the protein and the functional lipid headgroup (Ni-NTA or MCC) appear to govern the recruitment outcome. In maleimide chemistry, covalent conjugation proceeds via a single reaction between a cysteine residue and the lipid MCC group. By contrast, stable anchoring via His-tag/Ni-NTA coordination requires the multivalent assembly of several histidine residues with multiple Ni-NTA lipids. During this more complex binding process, steric interference from bulk crowders becomes critical, limiting the net enhancement in final protein surface density. Consistent with this mechanism, smaller PEG crowders imposed less steric interference during His-tag/Ni-NTA binding, yielding an observable enhancement in membrane recruitment (Figure 3).

### Regulation of Interfacial Protein Trafficking by Crowding-Driven Surface Condensation

Beyond the model His-tag/Ni-NTA and thiol–maleimide systems, we reconstituted the biologically relevant Ras–SOScat nucleotide exchange system to evaluate membrane recruitment across crowding regimes extending to crowding-driven phase transitions. Here, PEG5000-PE and membrane-anchored mCherry served as loose, polymer-like and compact, globular crowders, respectively.

Under PEG5000-PE crowding, SOScat recruitment initially aligned with our model-system results, as surface crowders shielded the membrane from bulk proteins and inhibited SOScat recruitment by Ras-GDP (Figure 5). Increasing the PEG5000-PE fraction above 0.8 mol % triggered a crowding-driven phase transition, as reported in our previous study (36), reversing this effect from inhibition to enhanced recruitment. In parallel Ras-free controls, SOScat showed no detectable binding at low PEG5000-PE densities but was readily recruited above 0.8 mol %, demonstrating that surface PEG condensates act as nonspecific hubs for recruiting cytosolic proteins to the membrane. Given the polymer-like flexibility shared by PEG chains and the intrinsically disordered regions (IDRs) of scaffold proteins, these findings suggest that membrane-associated scaffold condensates may similarly function as size-selective polymeric matrices that retain bulk proteins and amplify interfacial recruitment (Figure 12).

**Figure 12.**
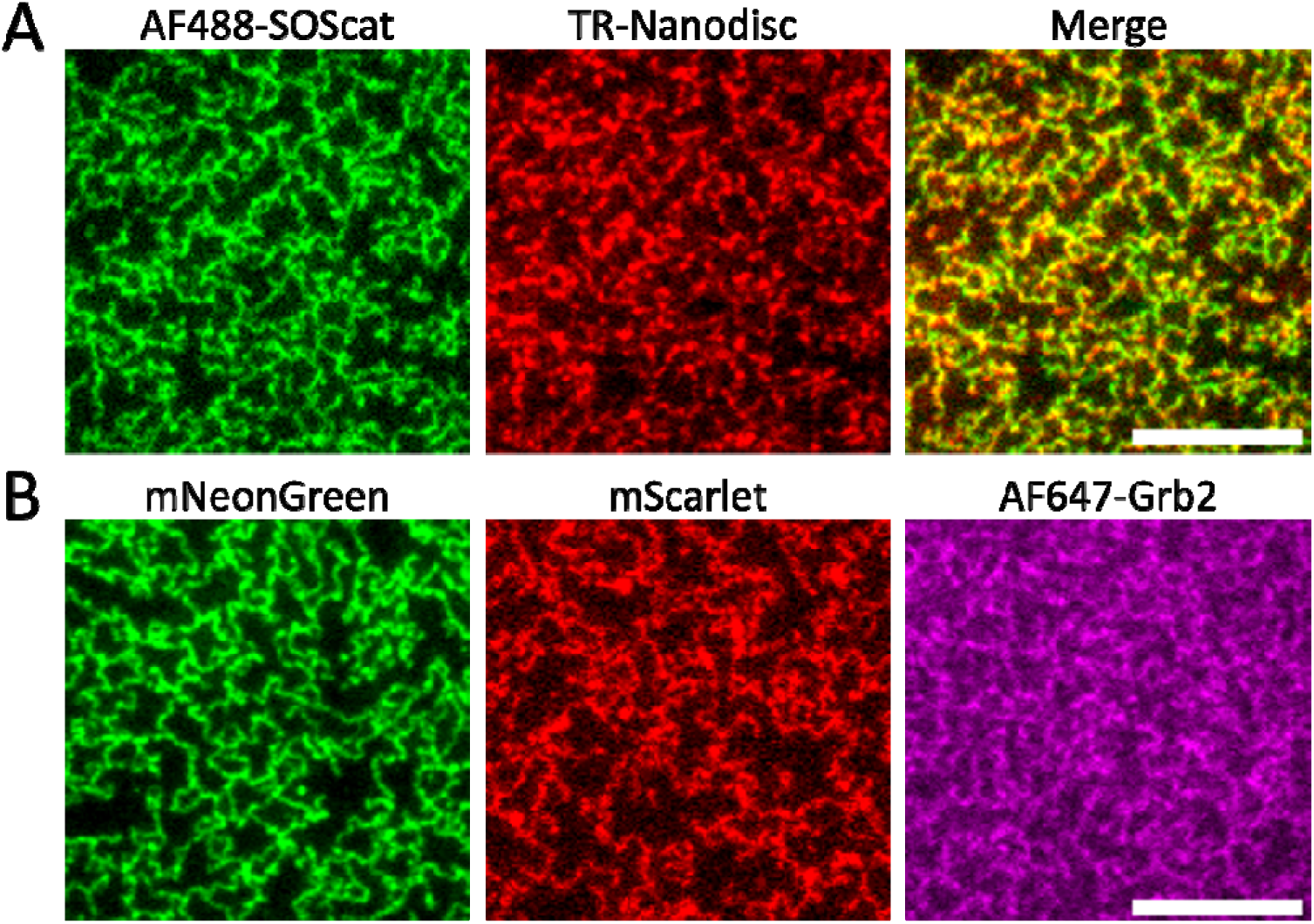
Nonspecific recruitment of SOScat and soluble proteins by surface PEG5000-PE condensates. (A) Colocalization of SOScat with surface PEG5000-PE condensates labeled via nanodisc-mediated lipid delivery, as described previously (36). Samples were prepared following condition (iii) in Figure 5. (B) Colocalization of three additional soluble proteins (mNeonGreen, mScarlet, and Grb2) with surface PEG condensates. All three proteins are effectively recruited to the condensates, suggesting that surface PEG condensates can act as nonspecific hubs for recruiting cytosolic proteins to the membrane.

For the compact crowder mCherry, moderate 2D surface crowding likewise inhibited Ras-mediated SOScat recruitment (Figure 6). Once mCherry surface density exceeded the threshold for crowding-driven condensation, however, SOScat recruitment surpassed uncrowded control levels. Crucially, Ras-free controls showed that mCherry condensates did not recruit SOScat on their own, indicating a mechanism distinct from PEG5000-PE condensation. Under mCherry condensation, membrane-anchored Ras became immobilized alongside condensed mCherry. While Ras within mCherry-rich domains was shielded from SOScat, accessible Ras within mCherry-deficient domains effectively recruited SOScat, further elevating local crowding and stabilizing Ras–SOScat complexes in domains complementary to the mCherry-rich regions (also see Figure 13).

**Figure 13.**
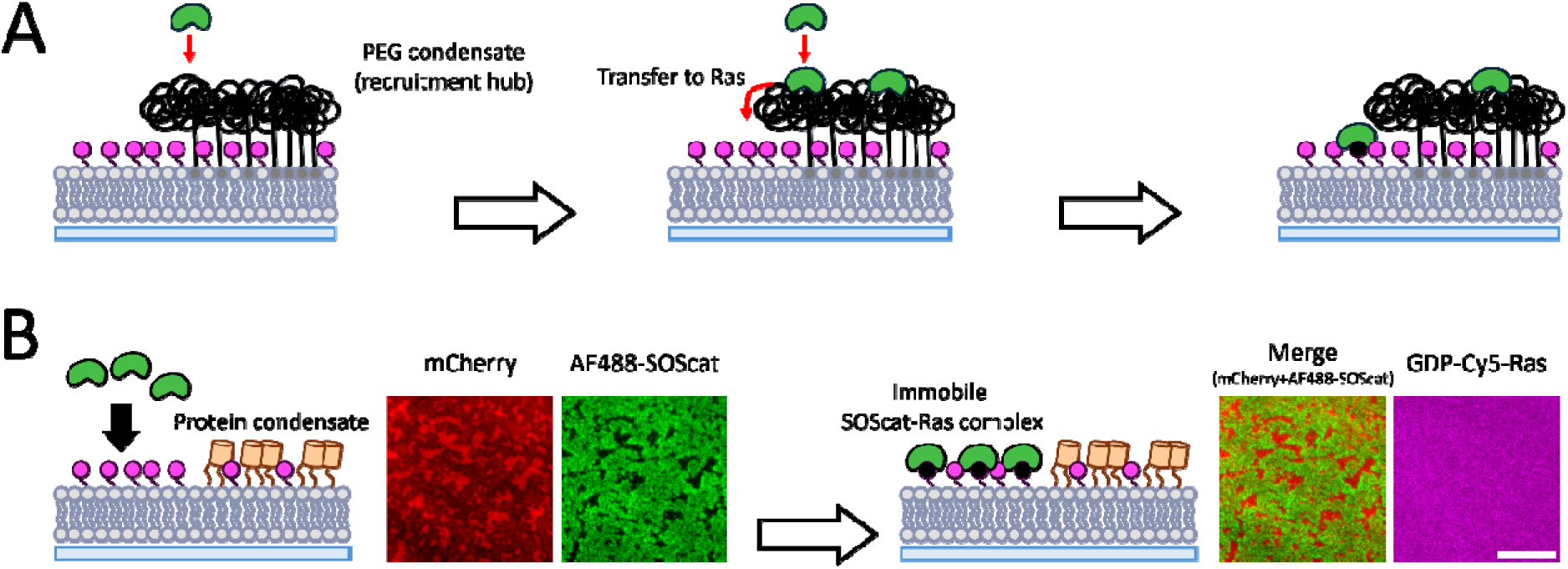
Proposed mechanisms for condensation-enhanced SOScat recruitment and rapid kinetic arrest of Ras nucleotide exchange. (A) Under PEG5000-PE condensation, surface PEG condensates amplify SOScat recruitment to the membrane. Recruited SOScat rapidly encounters proximal Ras around the PEG condensates, accounting for the fast initial Ras-GDP to Ras-GTP turnover in Figure 10A, before further reaction is arrested by the formation of stable, immobile Ras–SOScat complexes. (B) Under membrane-anchored mCherry condensation, 2D surface crowding drives SOScat recruitment into condensed domains complementary to the mCherry-rich domains. Rapid assembly of these SOScat domains accounts for the fast initial kinetics in Figure 10B, while subsequent nucleotide exchange is arrested by the formation of a stable, immobilized protein condensate layer on the membrane, as previously characterized (36).

Collectively, these findings demonstrate that the cell membrane cannot be viewed merely as a simple 2D plane. Instead, coexisting crowder and protein assemblies create a structured, multilayered interface that harnesses macromolecular crowding to regulate protein trafficking at the membrane.

### 2D Surface Crowding Switches Membrane-Associated Catalysis from Acceleration to Condensation-Driven Arrest

For reactions parallel to the membrane, weak to moderate 2D crowding acts as a homogeneous background, whereas stronger crowding can drive membrane-bound macromolecules into phase transitions that create a heterogeneous interfacial environment (35, 36, 46–48). To examine how 2D crowding governs interfacial turnover at a fundamental level, we reconstituted TEV proteolytic cleavage and SOScat-catalyzed Ras nucleotide exchange on SLBs and measured their kinetics across increasing crowder densities. Under homogeneous 2D crowding, both reactions were accelerated, with reaction time constants decreasing several-fold (Figures 8 and 9). Specifically, kinetic enhancement of TEV proteolysis peaked at 0.4 mol % PEG5000-PE in SLBs, whereas Ras nucleotide exchange accelerated continuously with increasing crowding independent of crowder identity or anchoring chemistry. Although different anchoring chemistries alter membrane binding strength and shift the threshold for crowding-driven phase transitions, homogeneous crowding consistently promoted interfacial catalysis, providing direct experimental evidence for previous theoretical predictions of crowding-induced kinetic acceleration (42, 49, 50).

Several theoretical studies have further predicted that continued increases in crowding eventually invert kinetic enhancement into inhibition (42, 49, 50). Consistent with these predictions, 2D crowding switched to strong kinetic inhibition once high surface crowding drove the crowders into a condensed phase (Figure 10). Under these condensed conditions, the kinetic traces exhibited a brief, rapid initial decay followed immediately by a plateau. This biphasic behavior reflects the interplay between two competing effects: condensation-enhanced SOScat recruitment accelerates initial turnover, while immobilization of membrane-bound reactants associated with crowder condensates arrests subsequent catalysis. From a biological perspective, local protein condensation or phase separation on the plasma membrane may therefore serve as an effective switch to modulate interfacial crowding and regulate membrane-associated enzymatic kinetics.

### Native Cell-Surface Crowding and Biological Implications for Membrane Signaling

Finally, we evaluated our *in vitro* reconstitution findings on living cells and compared them with the uncrowded GUV system (Figure 11). Combining transient transfection with nanodisc-mediated lipid delivery enabled us to reconstitute TEV proteolytic cleavage directly on the live-cell plasma membrane. Native crowding at the cell surface strongly suppressed the recruitment of His-tagged TEV protease via His-tag/Ni-NTA coordination while promoting its dissociation. Consequently, triggering proteolysis on live-cell membranes required micromolar concentrations of His-tagged TEV protease, comparable to those needed in untethered controls lacking nanodisc-delivered Ni-NTA lipids. This similarity indicates that His-tagged TEV protease predominantly cleaves cell-surface substrates through direct collisions from the bulk solution rather than via stable membrane tethering.

In contrast, TEV proteolysis reconstituted on uncrowded GUV membranes responded to nanomolar concentrations of bulk His-tagged TEV protease, representing an approximately 200-fold difference in the enzyme concentration required to initiate cleavage compared with living cells. This pronounced disparity between uncrowded model membranes and native plasma membranes underscores that dense interfacial crowding is an intrinsic physical property of living cells that has likely shaped the evolution of membrane-associated biomolecules. Rather than acting merely as a passive barrier, macromolecular crowding provides an effective mechanism for regulating biochemical reactions at membrane interfaces and must be accounted for when dissecting membrane signaling mechanisms at the molecular level.

### Conclusion

In this study, we systematically dissected how macromolecular crowding regulates membrane-associated reactions by resolving interfacial processes into pathways perpendicular and parallel to the lipid bilayer. For protein exchange perpendicular to the bilayer, 2D surface crowding and 3D bulk crowding exert distinct, dimensionality-dependent control. Homogeneous 2D surface crowding linearly suppressed membrane recruitment via steric shielding while coupling with crowding-driven phase transitions to promote dissociation. Conversely, 3D bulk crowding did not dissociate pre-bound proteins but strongly depended on binding chemistry, sterically interfering with multivalent His-tag/Ni-NTA coordination to permit only limited enhancement while amplifying single-step thiol–maleimide conjugation by approximately 3 orders of magnitude. In the reconstituted Ras–SOScat system, crowding-driven condensation reversed recruitment inhibition through crowder-specific mechanisms, with polymer-like PEG5000-PE condensates acting as nonspecific recruitment hubs and compact mCherry condensates concentrating Ras–SOScat complexes in complementary domains. For enzymatic reactions parallel to the membrane, homogeneous 2D crowding accelerated TEV proteolysis and Ras nucleotide exchange several-fold, whereas surface condensation inverted kinetic enhancement into rapid arrest through reactant immobilization.

Extending these *in vitro* findings to living cells confirmed that dense native cell-surface crowding suppresses tethered recruitment of His-tagged TEV protease and shifts proteolysis to a collision-driven regime, requiring enzyme concentrations approximately 200-fold higher than on uncrowded GUV membranes. Collectively, this work establishes that the plasma membrane functions not as a simple 2D plane, but as a crowded, multilayered interface in which crowding dimensionality, interfacial chemistry, and surface phase transitions cooperatively govern protein trafficking and catalysis. Accounting for macromolecular crowding as an active physical regulator is therefore essential for elucidating native membrane signaling mechanisms at the molecular level.

## Author Contributions

R.-H.B. J.-C.H. and C.-W.L. designed research; R.-H.B., W.-T.W., P.-T.H., W.-X. L., M.-C.Y., P.-T.L., and Y.-N.W. performed research; R.-H.B., W.-T.W., J.-C.H. and C.-W.L. analyzed and discussed data; and R.-H.B., W.-T.W., J.-C.H. and C.-W.L. wrote the paper.

## Materials and Methods

### Materials

1,2-dioleoyl-sn-glycero-3-phosphocholine (DOPC), 1,2-dioleoyl-sn-glycero-3-phosphate (sodium salt) (DOPA), 1,2-dioleoyl-sn-glycero-3-phosphoethanolamine-N-[methoxy(polyethylene glycol)-5000] (ammonium salt) (PEG5000-PE), 1,2-dioleoyl-sn-glycero-3-[(N-(5-amino-1-carboxypentyl)iminodiacetic acid)succinyl] (Ni² -NTA-DOGS; nickel salt), 1,2-dioleoyl-sn-glycero-3-phosphoethanolamine-N-[4-(p-maleimidomethyl) cyclohexane-carboxamide] (PE MCC; sodium salt) and 1,2-dioleoyl-sn-glycero-3-phosphoethanolamine-N-dibenzocyclooctyl (18:1 DBCO-PE) were purchased from Avanti Polar Lipids (Alabaster, AL). Polyethylene Glycol 600, Polyethylene Glycol 4000, Polyethylene Glycol 6000, Polyethylene Glycol 11000, Polyethylene Glycol 20000, Dextran 40 and Dextran 70 were purchased from TCI Chemicals (Tokyo Chemical Industry Co., Ltd.). Tris (2-carboxyethyl) phosphine (TCEP), 2-mercaptoethanol (BME), Texas Red-DHPE and fluorescein-DHPE (FITC-DHPE) were purchased from Thermo Fisher Scientific. Sulfuric acid (H SO) and hydrogen peroxide (H O) were purchased from Honeywell Fluka. Tris-buffered saline (TBS) was purchased from Protech Technology. Alexa Fluor 647 NHS ester and Alexa Fluor 488 maleimide were purchased from Lumiprobe. Guanosine 5′-triphosphate sodium salt hydrate (GTP), guanosine 5′-diphosphate sodium salt (GDP), and bovine serum albumin (BSA) were obtained from Sigma-Aldrich. 2′/3′-O-(2-aminoethylcarbamoyl)-guanosine-5′-triphosphate, labeled with Cy5 (EDA-GTP-Cy5, triethylammonium salt), and 2′/3′-O-(2-aminoethylcarbamoyl)-guanosine-5′-diphosphate, labeled with Cy5 (EDA-GDP-Cy5, triethylammonium salt), were purchased from Jena Bioscience.

### Preparation of small unilamellar vesicles (SUVs)

Small unilamellar vesicles (SUVs) were prepared from a lipid mixture consisting of DOPC, PEG-conjugated phospholipids of varying chain lengths (0-1 mol%), and DOPA (2 mol%) dissolved in chloroform. The solvent was removed using a rotary evaporator at 40 °C for 3 min to form a thin lipid film, followed by drying under a gentle nitrogen stream for 15 min to ensure complete removal of residual solvent.

The dried lipid film was rehydrated with 2 mL of deionized water (DI H O). The suspension was vortexed and repeatedly pipetted to resuspend the lipids, resulting in vesicles with heterogeneous size distributions. Small unilamellar vesicles were subsequently generated by tip sonication of the vesicle suspension until the solution became optically clear.

The lipid composition described above was used as a representative formulation for experiments investigating the effect of two-dimensional protein crowding on membrane protein recruitment. Lipid compositions were adjusted as required for different experimental conditions.

### Supported lipid bilayers (SLBs)

Supported lipid bilayers (SLBs) were formed via vesicle fusion on glass substrates. Glass coverslips (thickness 170 ± 5 µm; Ibidi) were cleaned by etching in freshly prepared piranha solution (3:1 v/v mixture of H SO and 30% H O) for 8 min. After thorough rinsing with deionized water and drying, the coverslips were assembled into flow chambers (Sticky-Slide VI 0.4; Ibidi).

A 1:1 (v/v) mixture of SUV suspension and Tris-buffered saline (TBS) was prepared immediately before use and introduced into the chamber. The system was incubated for 20 min at room temperature to allow vesicle adsorption, rupture, and formation of a supported lipid bilayer.

### GUV electroformation

Giant unilamellar vesicles (GUVs) were generated via electroformation on conductive indium tin oxide (ITO)-coated glass slides (3 cm × 3 cm). A chloroform stock (1.0 mg/mL total lipid) composed of 97.8 mol % POPC, 2 mol % POPG, and 0.2 mol % 18:1 Biotinyl Cap PE was uniformly cast onto the conductive face of each slide as a thin film, and residual solvent was evaporated under a gentle N stream for 30 min.

To construct the electroformation chamber, two lipid-coated slides were positioned with their conductive faces opposing each other across a rubber spacer (2 mm thick, 15 mm aperture diameter). After filling the cavity with 400 μL of 250 mM aqueous sucrose, the assembly was coupled to a custom-built alternating current (AC) field generator and subjected to a three-step sinusoidal AC protocol: vesicle swelling at 1.0 V (peak-to-peak) and 15 Hz for 60 min, growth at 3.0 V and 10 Hz for 120 min, and detachment at 3.0 V and 2 Hz for 30 min. Immediately upon completion, the GUV suspension was harvested for downstream experiments.

### Cell culturing

HEK293 (#60019), COS7 (#60094), and NIH:OVCAR3 (#60551) cell lines were obtained from the Bioresource Collection and Research Center. Cells were plated in ibiTreat 8-well plates at 3.6 × 10 cells/well in 198 μL of culture medium and incubated at 37 °C in a 5% CO atmosphere. Across all three lines, the basal media were formulated with 2 mM GlutaMAX, 1 mM sodium pyruvate, and 1% penicillin/streptomycin. HEK293 and COS7 cells were grown in DMEM with 10% FBS, whereas NIH:OVCAR3 cells were maintained in RPMI medium with 20% FBS and 0.01 mg mL ¹ bovine insulin.

### Protein purification

#### mCherry-tagged substrate

A pET28 vector encoding His –Factor Xa cleavage site–Cys–TEV cleavage site–mCherry was transformed into *Escherichia coli* BL21 (DE3) cells via heat shock. Transformed colonies were inoculated into 1 L of Terrific Broth (TB) medium and cultured at 37 °C with shaking until the optical density at 600 nm (OD) reached approximately 0.6. Protein expression was induced by addition of 1 mM isopropyl β-D-1-thiogalactopyranoside (IPTG), followed by incubation at 37 °C for 2 h. Cells were harvested by centrifugation at 6,000 × g for 20 min at 4 °C. The cell pellet was resuspended in 50 mL Ni-NTA lysis buffer (20 mM Tris–HCl, 500 mM NaCl, 20 mM imidazole, 10% glycerol, pH 8.0) and lysed by sonication on ice. Cell debris was removed by centrifugation at 15,000 × g for 30 min at 4 °C. The clarified lysate was loaded onto a HisTrap FF column (GE Healthcare) pre-equilibrated with Ni-NTA lysis buffer.After washing with lysis buffer to remove non-specifically bound proteins, the His -tagged protein was eluted with elution buffer (20 mM Tris–HCl, 500 mM NaCl, 500 mM imidazole, 10% glycerol, pH 8.0). The eluate was concentrated to approximately 500 µL and buffer-exchanged into size exclusion buffer (0.1 M phosphate buffer, pH 8.0) using an Amicon Ultra centrifugal filter unit (10 kDa molecular weight cutoff; Millipore). The sample was further purified by size exclusion chromatography using a Superdex 75 10/300 GL column (GE Healthcare) equilibrated with the same buffer. The N-terminal His tag was removed by incubation with Factor Xa protease. The cleavage mixture was reapplied to the HisTrap FF column to separate the cleaved protein from uncleaved protein and protease. The flow-through containing the tag-free protein was collected, aliquoted, flash-frozen in liquid nitrogen, and stored at −80 °C.

### Functional TEV protease

The pRK508 plasmid encoding TEV protease (S219V mutant) fused to an N-terminal His tag and maltose-binding protein (MBP), separated by a TEV cleavage site, was transformed into *Escherichia coli* BL21 (DE3) cells. Transformed colonies were cultured in 1 L of Terrific Broth medium at 37 °C until OD reached approximately 0.6. Protein expression was induced with 1 mM IPTG, and cells were incubated at 37 °C for an additional 3 h. Cells were harvested by centrifugation at 6,000 × g for 20 min at 4 °C and resuspended in 50 mL buffer A (50 mM HEPES, 1 M NaCl, 20 mM imidazole, 10% glycerol, pH 7.5). Cells were lysed by sonication on ice, and cell debris was removed by centrifugation at 15,000 × g for 30 min at 4 °C. The supernatant was applied to a HisTrap FF column pre-equilibrated with buffer A. After washing to remove non-target proteins, TEV protease was eluted using buffer C (50 mM HEPES, 50 mM NaCl, 400 mM imidazole, 10% glycerol, pH 7.5). The eluate was concentrated to approximately 5 mL and buffer-exchanged into buffer B (50 mM HEPES, 50 mM NaCl, 20 mM imidazole, 10% glycerol, pH 7.5) using an Amicon Ultra centrifugal filter unit (10 kDa MWCO). Further purification was performed by cation exchange chromatography using a HiTrap SP FF column (GE Healthcare). A salt gradient was generated by mixing buffer B and buffer D (50 mM HEPES, 400 mM NaCl, 20 mM imidazole, 10% glycerol, pH 7.5). TEV-containing fractions eluted at approximately 25% buffer D. The pooled fractions were concentrated and buffer-exchanged into size exclusion buffer, followed by size exclusion chromatography on a Superdex 75 10/300 GL column equilibrated with the same buffer. Fractions containing purified TEV protease were collected, and protein concentration was determined by UV–Vis spectrophotometry. Purified protein was aliquoted, flash-frozen in liquid nitrogen, and stored at −80 °C for subsequent labeling experiments.

### SOScat

The pET28 plasmid encoding SOS_cat_ (residues 566-1049) fused to an N-terminal His_6_ tag, separated by a TEV cleavage site, was transformed into *Escherichia coli* BL21 (DE3) cells. The transformed cells were grown at 37 °C in 1L Terrific Broth medium until OD_600_ reached 0.7. The culture was induced with 1 mM IPTG and allowed to grow overnight at 18 °C. Protein purification using a HisTrap FF column (GE Healthcare) and a Superdex 75 10/300 GL column (GE Healthcare) were performed as described in the mCherry-tagged substrate purification section. The N-terminal His tag was removed by treatment with TEV protease, and the cleaved sample was reapplied to the HisTrap FF column. The flow-through, containing the cleaved protein, was collected, aliquoted, flash-frozen, and stored at −80 °C for subsequent labeling experiments.

### H-Ras

The pSH406 plasmid encoding H-Ras S118C (residues 1–181) fused to an N-terminal His tag was transformed into *Escherichia coli* BL21 (DE3) cells via heat shock. Transformed cells were grown at 37 °C in 1 L of Terrific Broth (TB) medium until the optical density at 600 nm (OD) reached 0.8. Protein expression was induced with 100 µM IPTG, and the culture was incubated overnight at 18 °C. Cells were harvested by centrifugation at 3,500 rpm for 20 min at 4 °C. The resulting cell pellet was resuspended in ice-cold lysis buffer (50 mM Na HPO, 300 mM NaCl, 0.4 mM β-mercaptoethanol, 1 mM PMSF, and a small amount of DNase, pH 8.0) and lysed by probe sonication on ice. Cell debris was removed by centrifugation at 20,000 rpm for 30 min at 4 °C. The clarified lysate was applied to a HisTrap FF column (GE Healthcare) pre-equilibrated with the same lysis buffer. Bound proteins were eluted stepwise using 0, 60, 200, and 500 mM imidazole. Eluted fractions were analyzed by SDS-PAGE, and those containing the target protein were pooled. The N-terminal His tag was cleaved by TEV protease. The cleavage mixture was reapplied to the HisTrap FF column to separate cleaved H-Ras from uncleaved protein and TEV protease. The flow-through, containing the cleaved protein, was collected and concentrated using an Amicon Ultra centrifugal filter unit (10 kDa MWCO). For further purification, the concentrated H-Ras was loaded onto a Superdex 75 30/300 gel filtration column (GE Healthcare) equilibrated with SEC buffer (20 mM Tris, 200 mM NaCl, and 0.5 mM TCEP, 10% glycerol, pH8.0). Fractions containing pure H-Ras were collected, and protein concentration was determined by UV–Vis spectrophotometry. Purified protein was aliquoted, flash-frozen in liquid nitrogen, and stored at −80 °C.

### Protein labeling

#### Maleimide

Alexa Fluor 488 maleimide dye was dissolved in anhydrous dimethyl sulfoxide to make a 10 to 20 mM working stock. The dye was added to the protein within three-fold molar excess over protein concentration to avoid overlabeling. The reaction mixture was incubated at room temperature for 2 h. The reaction was quenched by addition of dithiothreitol (DTT) to a final concentration of 10 mM. Excess unreacted dye was removed using an Amicon Ultra centrifugal filter unit by repeated concentration and dilution with labeling buffer. The concentrated protein was loaded to an analytical-grade size exclusion column (S75; GE Healthcare) for further purification. The fractions of the purified protein were collected and concentrated. Finally, the labeled protein was aliquoted and stored at −80 °C after flash freezing.

#### NHS ester

Protein fluorescence labeling was performed at a 1:1 molar ratio of dye to protein. Alexa Fluor 647 NHS ester was dissolved in anhydrous DMSO to prepare a 2 mg/mL stock solution. The TEV protein solution was adjusted to a volume ninefold greater than that of the dye stock to maintain a 9:1 volume ratio (protein:dye) upon mixing. Following addition of the dye stock, the labeling reaction was conducted at room temperature for 1 h, followed by further incubation at 4 °C for 8 h. Precipitated material was removed by ultracentrifugation. Unreacted dye was subsequently removed using an Amicon Ultra centrifugal filter unit (10 kDa molecular weight cutoff [MWCO]; Millipore), and the sample was concentrated. The concentrated protein was further purified by size exclusion chromatography using a Superdex 75 column (GE Healthcare). Protein concentration and labeling efficiency were determined by UV–Vis spectrophotometry. Finally, the labeled protein was aliquoted, flash-frozen in liquid nitrogen, and stored at −80 °C.

### Peptide synthesis

A solution of 1 mmol Fmoc-Lys (Boc)-OH and DIPEA in 5 mL of dry DCM was added to a separate solution containing 1 mmol 2-chlorotrityl resin in 7 mL of dry DCM under a nitrogen atmosphere. The mixture was stirred for 2 hours, after which MeOH was added to cap any unreacted resin terminals. The solid product was subsequently filtered and dried under reduced pressure.

The loading capacity of the resin was determined using a fixed amount of resin. The Fmoc protecting group was cleaved with 0.5 mL of 20% (v/v) piperidine in DMF, and the absorbance of the resulting solution was measured at 300 nm by UV-Vis spectroscopy. The loading capacity of Fmoc-Lys (Boc)-resin was calculated to be 0.509 mmol/g using the following relationship:

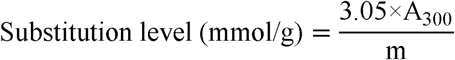

where m is the mass of resin in mg, and A_300_ is the absorbance at 300 nm.

All peptides were synthesized manually on a 0.1 mmol scale using Fmoc-Lys (Boc)-resin (0.509 mmol/g) to generate peptides with a C-terminal amide. Fmoc deprotection was performed in DMF containing 20% (v/v) piperidine for 5 minutes, repeated three times. Amino acid coupling reactions were carried out in DMF using a four-fold excess of Fmoc-protected amino acid, 4 equivalents of HATU, and 10 equivalents of DIPEA for 25 minutes. Peptides were cleaved from the resin using a mixture of TFA (4.75 mL), triisopropylsilane (0.125 mL), and water (0.125 mL). Purification was performed by semi-preparative HPLC using a linear gradient of acetonitrile in water containing 0.1% (v/v) TFA. All peptides were confirmed to be >90% pure by analytical HPLC and MALDI-TOF mass spectrometry.

### Experiments using click chemistry

For related experiments, supported lipid bilayers (SLBs) were prepared from small unilamellar vesicles (SUVs) composed of 93 mol% DOPC, 5 mol% DBCO-PE, and 2 mol% DOPA on piranha-etched glass substrates. DBCO-PE lipids were covalently conjugated to mCherry via copper-free click chemistry. SUVs were prepared by mixing lipids in chloroform at a molar ratio of DOPC:DBCO-PE:DOPA = 93:5:2. The lipid mixture was evaporated using a rotary evaporator at 40 °C for 3 min and subsequently dried under a nitrogen stream for 15 min to form a lipid film. The film was rehydrated in 2 mL deionized water and sonicated to produce homogeneous SUVs.

Glass substrates were cleaned with piranha solution (H SO :H O = 3:1 v/v), thoroughly rinsed with deionized water, dried under nitrogen, and assembled into flow chambers. SUVs were mixed with TBS buffer at a 1:1 (v/v) ratio and incubated for 20 min to allow SLB formation. Cys-mCherry (25–30 µM) was first reacted with eight equivalents of Azide-PEG -NHS ester in PBS at 37 °C for 4 h to introduce azide functional groups. The modified mCherry was then incubated with DBCO-PE-containing SLBs at room temperature for 10 h to achieve copper-free click conjugation. By adjusting the protein concentration, the surface density of mCherry on the SLBs could be precisely controlled. Unbound proteins were removed by extensive washing with PBS prior to imaging. Fluorescence images were acquired using a Nikon ECLIPSE Ti2-E microscope equipped with a 100× 1.49 NA oil-immersion TIRF objective.

### Experiments using maleimide chemistry

Supported lipid bilayers (SLBs) were prepared from small unilamellar vesicles (SUVs) composed of 92 mol% DOPC, 4 mol% Ni² -NTA DOGS, and 4 mol% MCC-PE on piranha-etched glass substrates. PE-MCC lipids were subsequently labeled with mCherry via maleimide–thiol coupling chemistry. SUVs were prepared by mixing lipids in chloroform at a molar ratio of DOPC:Ni² -NTA DOGS:MCC-PE = 92:4:4. The solvent was removed using a rotary evaporator at 40 °C for 3 min to form a dried lipid film, followed by additional drying under a nitrogen stream for 15 min. The lipid film was rehydrated in 2 mL of deionized water and resuspended by vortexing and pipetting. A homogeneous SUV suspension was obtained by probe-tip sonication to disrupt larger vesicles.

Glass substrates were treated with freshly prepared piranha solution (H SO :H O = 3:1 v/v), thoroughly rinsed with deionized water, dried under nitrogen gas, and assembled into flow chambers. SUVs were mixed with TBS buffer at a 1:1 (v/v) ratio and introduced into the chamber for 20 min to allow SLB formation. Residual membrane defects were blocked by incubation with 1 mg/mL bovine serum albumin (BSA) for 15 min. Cys-mCherry (250 nM) was incubated with the SLBs for 20 min to enable covalent conjugation to MCC-PE lipids via maleimide coupling. Unbound protein was removed by washing with TBS buffer. Remaining unreacted maleimide groups were quenched by β-mercaptoethanol (β-ME). Fluorescence imaging was performed using a Nikon ECLIPSE Ti2-E microscope equipped with a 100× oil-immersion TIRF objective (NA 1.49). Uniform membrane-associated mCherry fluorescence was observed in SLBs composed of 92 mol% DOPC, 4 mol% Ni² -NTA DOGS, and 4 mol% MCC-PE. Bilayer mobility and membrane fluidity were characterized by fluorescence recovery after photobleaching (FRAP).

### TEV proteolytic reaction

The mCherry-tagged substrate containing a TEV recognition sequence and a C-terminal cysteine residue was used as the fluorescent signal output. Supported lipid bilayers (SLBs) were prepared with 4 mol% MCC-PE and 4 mol% Ni-NTA lipids. Upon addition of His-tagged TEV protease to SLBs functionalized with the mCherry-tagged substrate, TEV was recruited to the membrane via Ni-NTA-His interactions. Proteolytic cleavage at the TEV recognition site resulted in the release of mCherry from the membrane into solution. The progressive decrease in membrane-associated mCherry fluorescence was used as a readout of proteolytic activity.

Fluorescence signals from both mCherry and Alexa Fluor 647–labeled TEV were recorded simultaneously. The average fluorescence intensity of each image was converted to the corresponding surface molecular density using a previously established calibration curve. This quantitative conversion enabled analysis of how enzymatic reaction rates and catalytic activity were modulated by environmental directionality. Time-lapse images were acquired at 5 s intervals, and the instantaneous TEV turnover rate was calculated from the time-dependent change in substrate density on the membrane.

### Ras-SOS nucleotide exchange

The conserved core domain of Ras was covalently tethered to the membrane through thiol–maleimide crosslinking. Supported lipid bilayers (SLBs) were prepared using 97 mol% DOPC and 3 mol% MCC-PE. Membrane-anchored Ras was subsequently loaded with Cy5-labeled GDP. Upon addition of Alexa Fluor 488-labeled SOScat together with excess unlabeled GTP, the SOScat-catalyzed nucleotide exchange reaction was initiated. During this process, Ras released Cy5–GDP and, with high probability, incorporated unlabeled GTP. Because Cy5–GDP molecules that diffuse into the bulk solution are not detectable under TIRF microscopy, the reduction in membrane-associated Cy5 fluorescence directly reflects the SOScat-mediated nucleotide exchange rate. This approach enables quantitative analysis of the reaction kinetics.

### TIRF Microscopy

Imaging was performed using a Nikon Eclipse Ti inverted microscope equipped with a total internal reflection fluorescence (TIRF) module and an iXon electron-multiplying charge-coupled device (EMCCD) camera (Andor Technology). TIRF imaging was conducted using a Nikon 100× oil-immersion objective (NA 1.49), together with a TIRF illuminator, Perfect Focus system, motorized stage, and a U-N4S four-laser launch system (Nikon) as the excitation source.

The microscope was equipped with solid-state lasers at 488 nm, 561 nm, and 640 nm, controlled by a built-in acousto-optic tunable filter. Laser output powers were set to 5.2 mW (488 nm), 6.9 mW (561 nm), and 7.8 mW (640 nm), measured with the field aperture fully open. Fluorescence emission was filtered using a 405/488/561/638 nm Quad TIRF filter set (Chroma Technology Corp.).

### Imaging Analysis

Time-lapse image stacks were analyzed using the Plot Z-axis Profile function in ImageJ to obtain the mean fluorescence intensity over time. This analysis quantified the decrease in membrane-associated mCherry fluorescence during the proteolytic reaction, or the corresponding increase in fluorescence from Alexa Fluor 647-labeled TEV.

