## Supporting information for "Dimensionality of Molecular Crowding Regulates Protein Recruitment and Signaling at Membrane Interfaces"

### Title:

*Corresponding emails: chunweilin@mx.nthu.edu.tw

### Supporting Information

**A**

| Parameter set | 0 | 1 | 2 | 3 | 4 |
| --- | --- | --- | --- | --- | --- |
| Exposure time | 50ms | 50ms | 20ms | 20ms | 20ms |
| Gain | 2 (300) | 1 (300) | 1 (300) | 1 (300) | 1 (300) |
| power | 70% | 20% | 10% | 5% | 2% |

| | | | | | | |
| --- | --- | --- | --- | --- | --- | --- |
| Intensity ratio in parameter set | **Set 0 : Set 1** | 1 | 0.072 | | | |
| | **Set 1 : Set 2** | | 1 | 0.219 | | |
| | **Set 2 : Set 3** | | | 1 | 0.503 | |
| | **Set 3 : Set 4** | | | | 1 | 0.395 |

| | | | | | | |
| --- | --- | --- | --- | --- | --- | --- |
| Intensity ratio in parameter set | **Set 0 : Set 1** | **1** | **0.072** | | | |
| | **Set 0 : Set 2** | **1** | | **0.0158** | | |
| | **Set 0 : Set 3** | **1** | | | **0.0079** | |
| | **Set 0 : Set 4** | **1** | | | | **0.0031** |

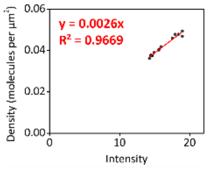


**B**

| parameter | 0 | 1 | 2 | 3 | 4 |
| --- | --- | --- | --- | --- | --- |
| Exposure time | 50ms | 50ms | 20ms | 20ms | 20ms |
| Gain | 2 (300) | 1 (150) | 1 (150) | 1 (150) | 1 (150) |
| power | 50% | 20% | 10% | 5% | 20% |

| | | | | | | |
| --- | --- | --- | --- | --- | --- | --- |
| Intensity ratio in parameter set | **Set 0 : Set 1** | 1 | 0.098 | | | |
| | **Set 1 : Set 2** | | 1 | 0.224 | | |
| | **Set 2 : Set 3** | | | 1 | 0.493 | |
| | **Set 2 : Set 4** | | | 1 | | 2.022 |

| | | | | | | |
| --- | --- | --- | --- | --- | --- | --- |
| Intensity ratio in parameter set | **Set 0 : Set 1** | 1 | 0.098 | | | |
| | **Set 0 : Set 2** | 1 | | 0.0220 | | |
| | **Set 0 : Set 3** | 1 | | | 0.0108 | |
| | **Set 0 : Set 4** | 1 | | | | 0.0445 |

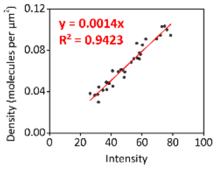


**C**

| Set | 0 | 1 |
| --- | --- | --- |
| Exposure time | 120ms | 120ms |
| Gain | 3 (300) | 3(300) |
| power | 70% | 10% |

| | | | |
| --- | --- | --- | --- |
| Intensity ratio in parameter set | **Set 0 : Set 1** | 1 | 0.152 |

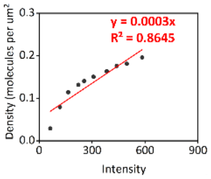


**D**

| Set | 0 | 1 |
| --- | --- | --- |
| Exposure time | 70ms | 70ms |
| Gain | 3 (300) | 3(300) |
| power | 50% | 5% |

| | | | |
| --- | --- | --- | --- |
| Intensity ratio in parameter set | **Set 0 : Set 1** | 1 | 0.108 |

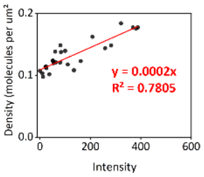


Figure S1. The calibration parameters for the estimate of molecule density on the membrane. (A) Calibration parameters for mCherry (table, left). A linear correlation is observed between the number of mCherry molecules on the SLB and the corresponding total fluorescence intensities from single-molecule images (plot, right). The number of mCherry molecules at the single-molecule level was quantified using ImageJ with the TrackMate plugin. Ratios of total fluorescence intensities from images acquired under two different EMCCD settings, at substrate densities at or above the single-molecule level, were used to calculate the molecular surface density per square micrometer on the SLB. Additional details are provided in the Results section. (B–D) Calibration parameters for His4-TEV (B), Cy5-GDP (C), and Alexa Fluor 488 labeled SOScat (D).

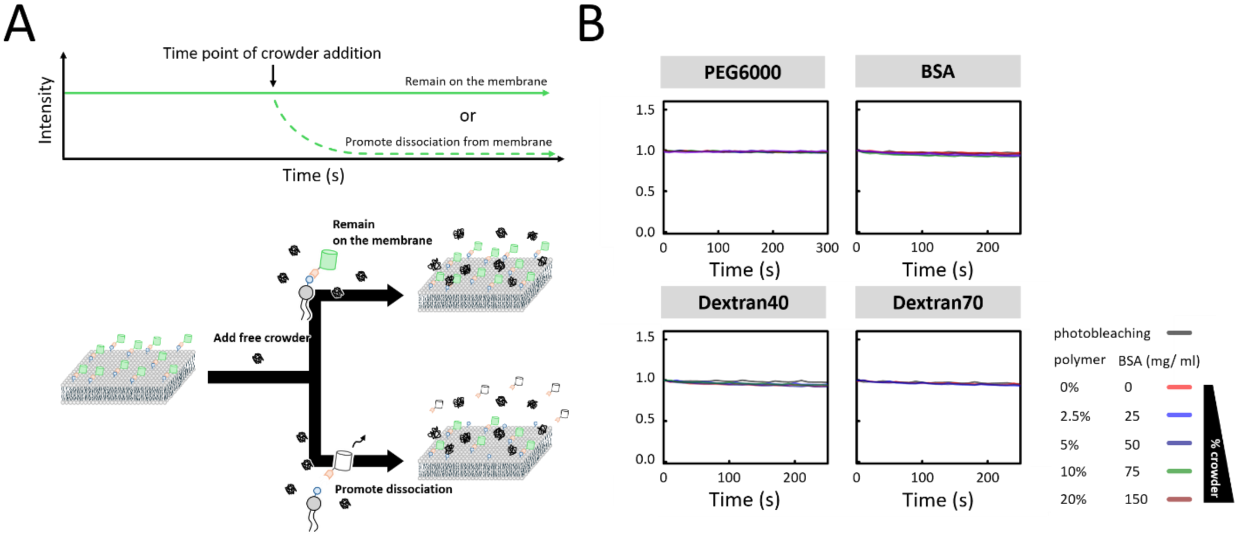


**Figure S2.** Dissociation of membrane-anchored eGFP is independent of 3D bulk crowding. (A) Schematic illustration of the dissociation assay in panel B. His-tagged eGFP is first anchored onto supported lipid bilayers via His-tag/Ni-NTA coordination by incubating for 5 min. After unbound eGFP is removed by washing, bulk crowders are introduced into the solution at varying concentrations to test whether 3D crowding mediates protein dissociation. Crowder-promoted dissociation would result in a decay in membrane-associated eGFP fluorescence. (B) Fluorescence intensity traces of membrane-anchored eGFP across different bulk crowders and concentrations show no apparent decay relative to uncrowded controls, indicating that 3D bulk crowding does not promote dissociation of pre-bound proteins from the membrane.

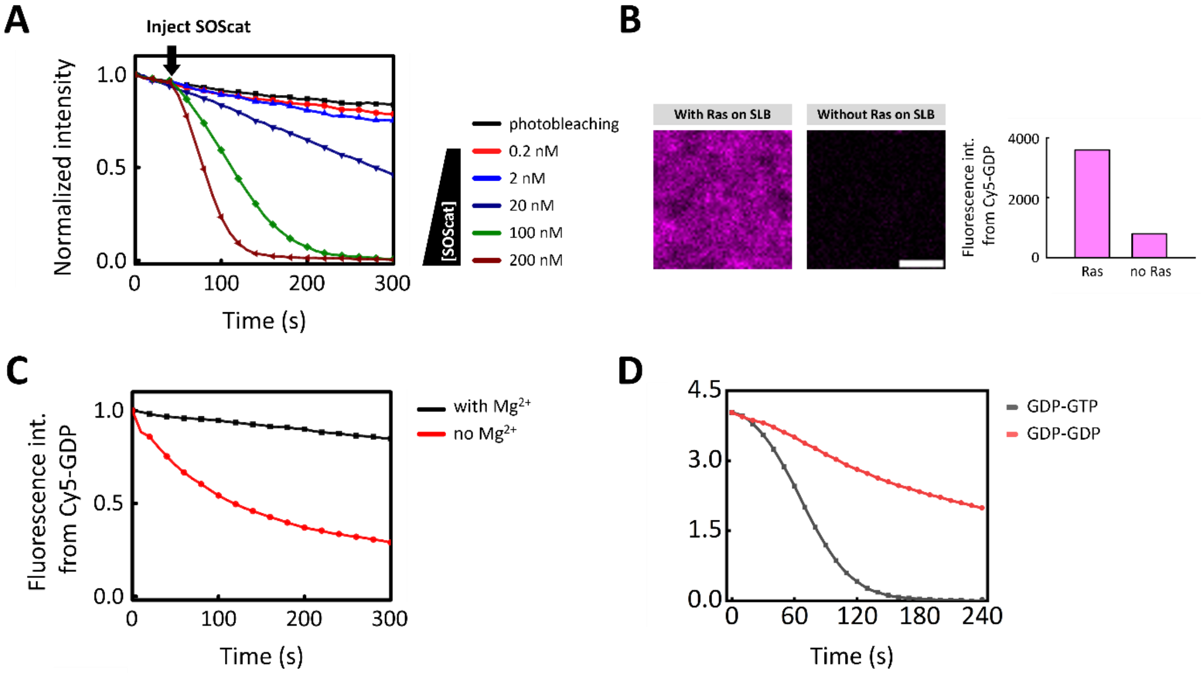


**Figure S3.** *In vitro* reconstitution of SOScat-catalyzed Ras nucleotide exchange on supported lipid bilayers (SLBs) using Cy5-labeled GDP (Cy5-GDP) as a fluorescent probe, as described previously (*Science* **345**, 50-54 (2014)). (A) Fluorescence intensity traces showing the decay of Cy5-GDP as SOScat converts membrane-anchored Ras-GDP into Ras-GTP, with higher SOScat concentrations yielding faster decay kinetics. Briefly, Ras was anchored onto the SLB via thiol–maleimide conjugation, unreacted MCC-PE lipids were quenched with β-mercaptoethanol (BME), and Ras was loaded by incubation with 0.001 mM Cy5-GDP. Nucleotide exchange was initiated by adding TBS containing 1 mM GTP, 5 mM $MgCl_2$, and 0.2–200 nM SOScat. (B) Fluorescence intensity analysis comparing specific Cy5-GDP loading onto membrane-anchored Ras with the background signal from nonspecific Cy5-GDP binding to the SLB. (C) Control measurements in the absence of $Mg^{2+}$, where weak nucleotide binding by Ras leads to rapid spontaneous decay of Cy5-GDP fluorescence. (D) Comparison of SOScat-catalyzed nucleotide exchange triggered by unlabeled GTP (GDP-to-GTP) versus unlabeled GDP (GDP-to-GDP). Consistent with previous studies (refs), GDP-to-GTP exchange proceeds faster than GDP-to-GDP exchange.

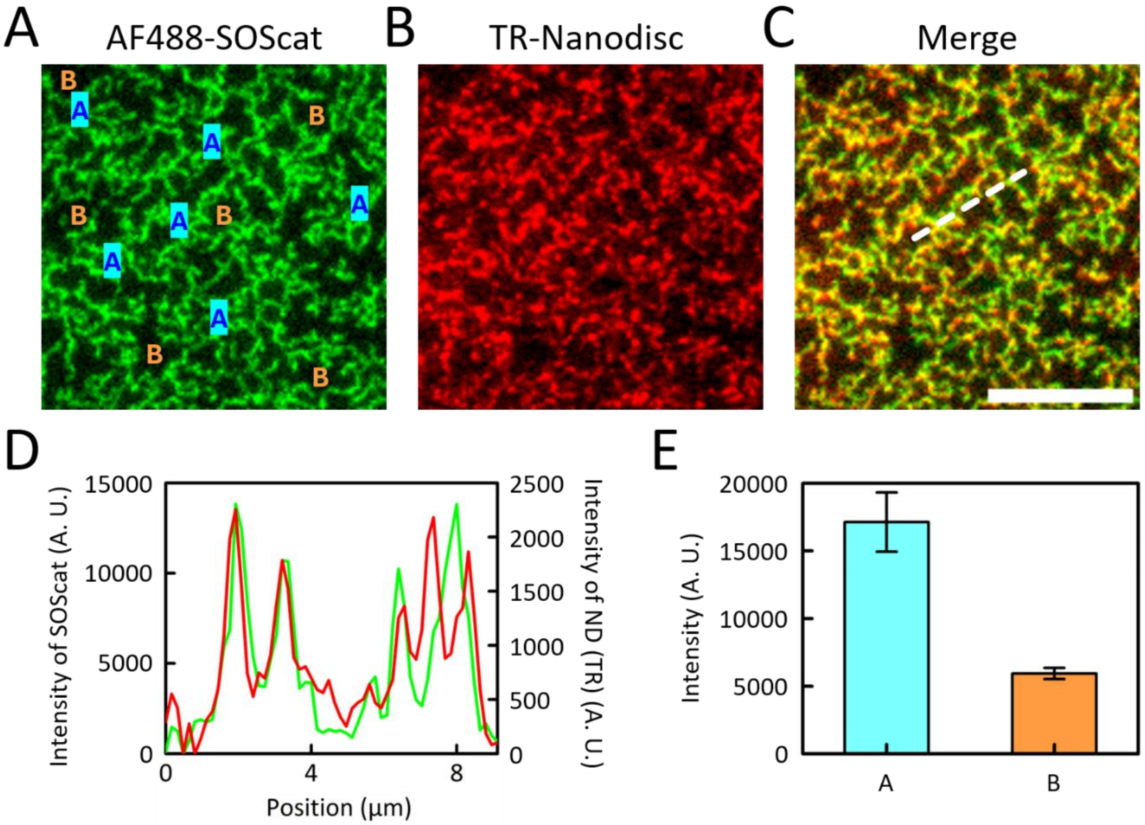



**Figure S4.** Colocalization and fluorescence intensity analysis of SOScat with surface PEG5000-PE condensates on supported lipid bilayers. (A) Representative TIRF image of Alexa Fluor 488-labeled SOScat showing its inhomogeneous lateral distribution on the membrane. Markers “A” and “B” denote spots at a PEG condensate and the surrounding membrane, respectively, used for the intensity comparison in panel E. (B) Corresponding TIRF image of crowding-induced PEG5000-PE condensates labeled via nanodisc-mediated lipid delivery, as described previously (ref). (C) Merged image of panels A and B displaying colocalization of SOScat with the PEG condensates. (D) Fluorescence intensity profile along the dashed line in panel C, revealing spatial overlap between SOScat and the PEG condensate and suggesting that surface PEG condensates act as recruitment hubs for SOScat. (E) Quantitative comparison of SOScat fluorescence intensity at PEG condensates (spots of “A”) and the surrounding membrane (spots of “B”), indicating a 3-fold higher intensity at the condensates.

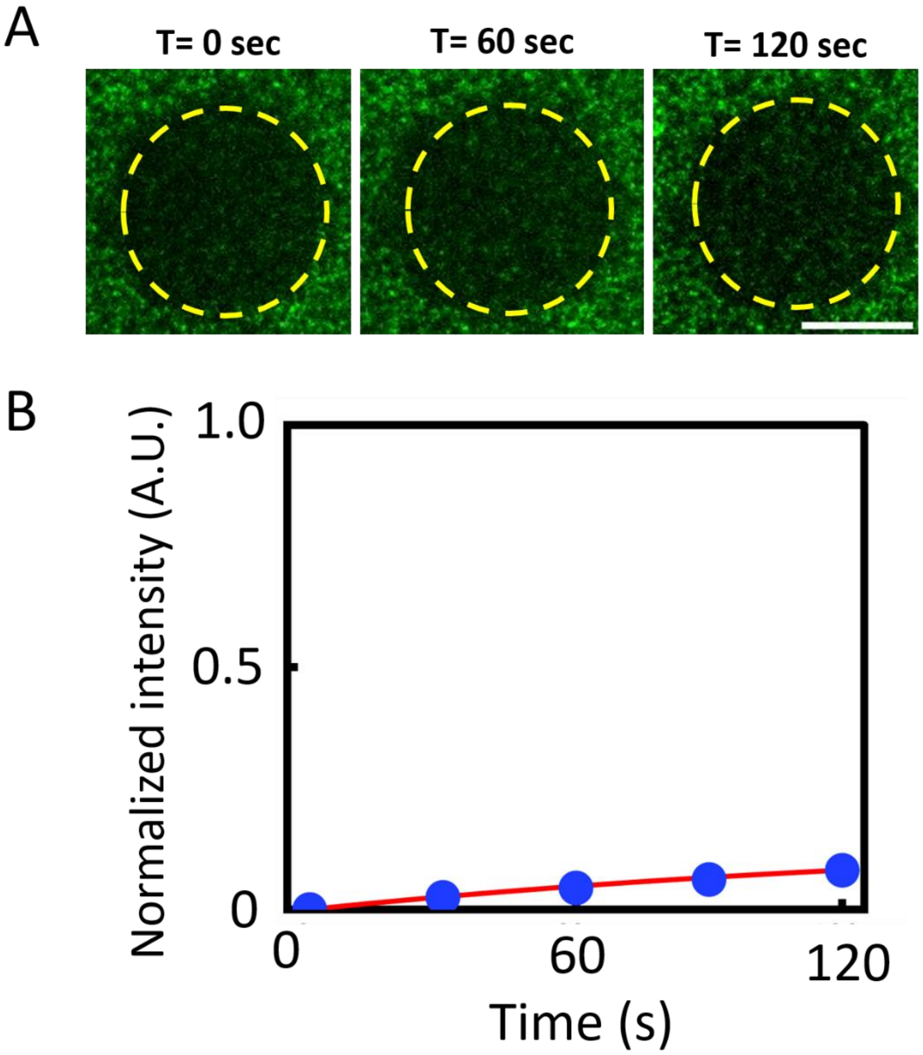


**Figure S5.** Fluorescence recovery after photobleaching (FRAP) analysis of SOScat recruited to supported lipid bilayers containing membrane-anchored Ras-GDP and PEG5000-PE, corresponding to condition (vi) in Figure 5. (A) Time-lapse TIRF snapshots recorded during the FRAP measurement. (B) Fluorescence intensity recovery trace derived from the FRAP TIRF images. The low fluorescence recovery (~10% after 120 s) indicates limited mobility of membrane-bound SOScat. Together with the inhomogeneous distribution of SOScat and the relatively homogeneous distribution of Ras-GDP observed in the TIRF images in Figure 5, this result suggests that SOScat is recruited to the membrane primarily via surface PEG condensates.

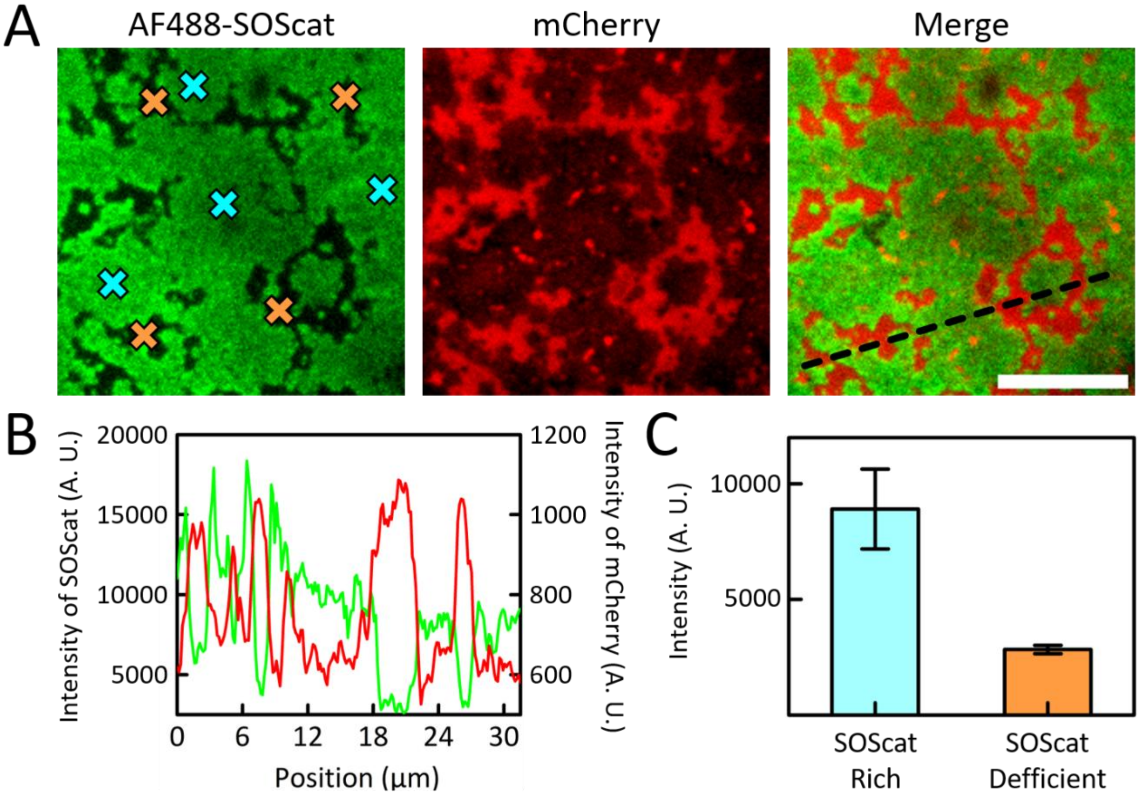


**Figure S6.** Spatial distribution and fluorescence intensity analysis of SOScat relative to surface mCherry condensates on supported lipid bilayers. (A) Representative TIRF images of crowding-induced mCherry condensates, as described previously (ref), Alexa Fluor 488-labeled SOScat showing its inhomogeneous lateral distribution on the membrane, and the merged overlay. The merged image reveals complementary localization between SOScat and mCherry-rich condensates. (B) Fluorescence intensity profiles along the dashed line in panel A, showing anti-colocalization between SOScat and the mCherry condensate and suggesting that SOScat is preferentially recruited to mCherry-deficient domains rather than to mCherry condensates. (C) Quantitative comparison of SOScat fluorescence intensity at mCherry condensate spots and the surrounding mCherry-deficient membrane, indicating an approximately 3-fold higher SOScat intensity in the surrounding membrane.

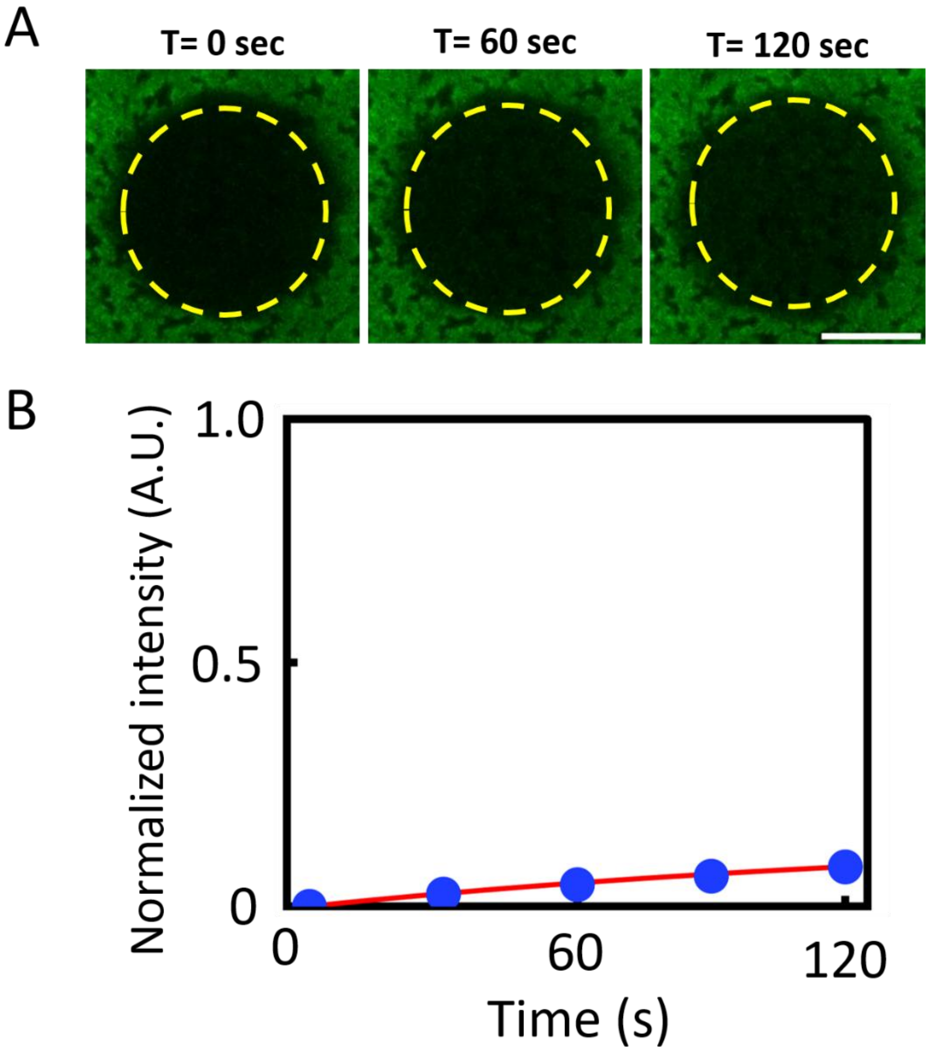


**Figure S7.** Fluorescence recovery after photobleaching (FRAP) analysis of SOScat recruited to supported lipid bilayers containing membrane-anchored Ras-GDP and membrane-anchored mCherry, corresponding to condition (vi) in Figure 6. (A) Time-lapse TIRF snapshots recorded during the FRAP measurement. (B) Quantitative fluorescence intensity recovery trace from the photobleached region in panel A. The low fluorescence recovery (~5% after 120 s) indicates limited mobility of membrane-bound SOScat. Together with the complementary inhomogeneous distributions of SOScat and mCherry observed in the TIRF images, this result suggests that while Ras within mCherry-rich domains is shielded from SOScat, accessible Ras within mCherry-deficient domains recruits SOScat, further elevating local crowding and stabilizing Ras–SOScat complexes within those regions.

| | PEGylated lipid (mol%) | | | |
| --- | --- | --- | --- | --- |
| | 0.2% PEG5000-PE | 0.4% PEG5000-PE | 0.8% PEG5000-PE | 1.5% PEG5000-PE |
| 0%PEG | $t_1 = 1243.0$ | $t_1 = 836.4$ | $t_1 = 1641.7$ | $t_1 = 1492.8$ |
| 0.2-1.5% PEG | $t_1 = 1559.9$ | $t_1 = 132.9$ | $t_1 = 424.9$ | $t_1 = 356.6$ |

**Table S1.** Fitted time constants ($t_1$) of the kinetic traces in Figure 8 obtained by fitting to the single-exponential function $y = A_1 \exp(-x/t_1) + y_0$.

**Ras nucleotide exchange reaction with crowding**

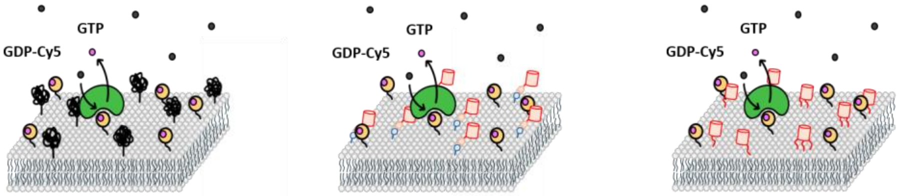


| **Crowder** | **PEGylated lipid** | **mCherry** | **mCherry** |
| --- | --- | --- | --- |
| **Chemistry with bilayer** | **Doping** | **His-tag** | **Click** |

| PEG lipid (mol%) | $t_1$ (s) | mCherry density (molecules/ $\mu m^2$) | $t_1$ (s) | mCherry density (molecules/ $\mu m^2$) | $t_1$ (s) |
| --- | --- | --- | --- | --- | --- |
| 0 | 208.6 | 0 | 394.0 | 0 | 108.3 |
| 0.2 | 248.1 | 126 | 242.9 | 1496 | 82.8 |
| 0 | 352.2 | 0 | 328.2 | 0 | 114.7 |
| 0.4 | 252.5 | 938 | 83.5 | 6693 | 34.4 |
| 0 | 318.5 | 0 | 449.4 | 0 | 163.1 |
| 0.8 | 106.2 | 4918 | 82.0 | 8839 | 24.5 |

**Table S2.** Fitted time constants ($t_1$) of the kinetic traces in Figure 9 obtained by fitting to the single-exponential function $y = A_1 \exp(-x/t_1) + y_0$.

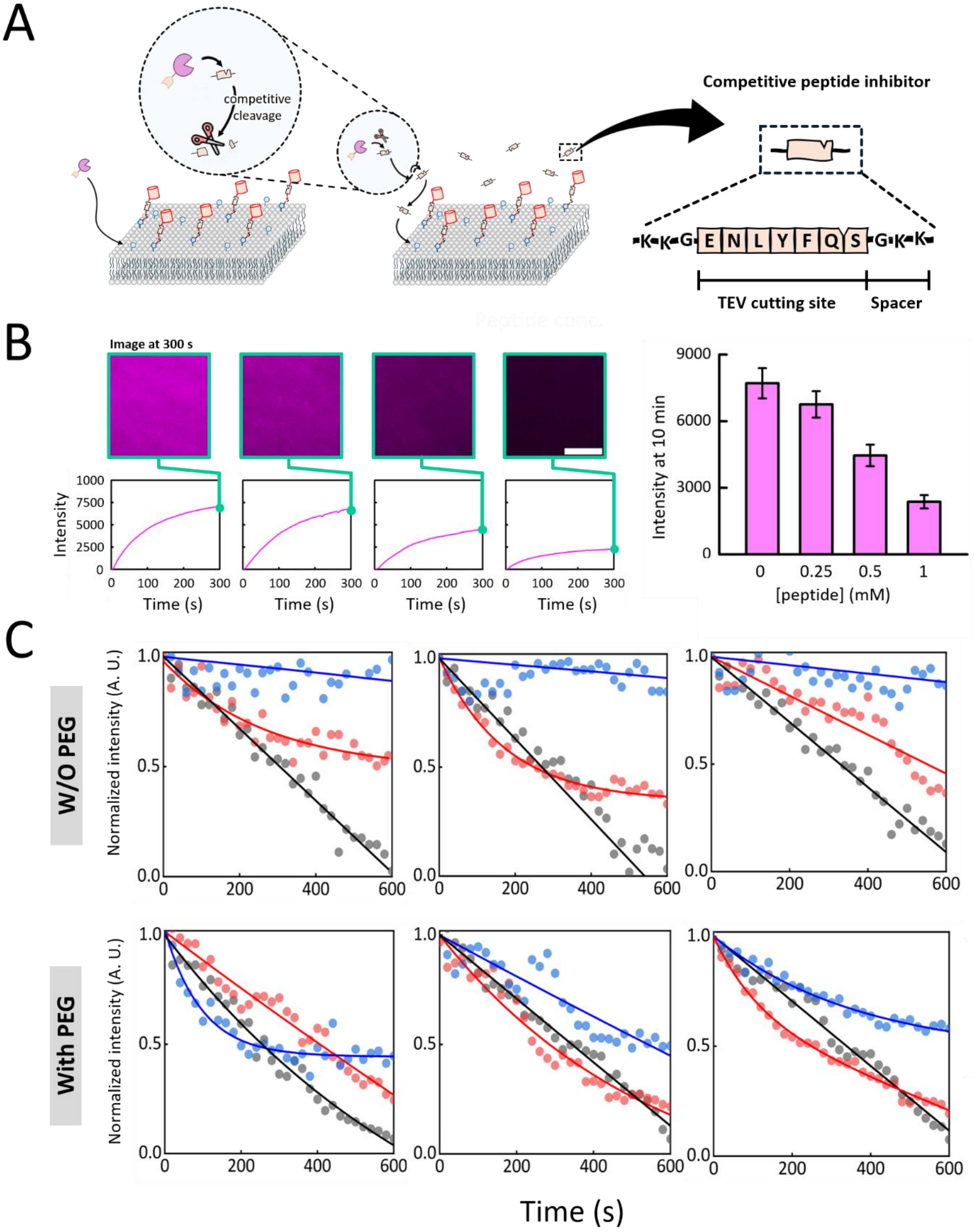


**Figure S8.** Effect of 2D surface crowding on substrate competition during TEV proteolysis on supported lipid bilayers. (A) Schematic illustration of the competitive cleavage assay, in which soluble peptide substrates containing a central TEV cleavage sequence (ENLYFQS) symmetrically flanked by N-terminal KKG and C-terminal GKK motifs are introduced into the bulk solution to evaluate how 2D crowding modulates competition with mCherry-labeled substrates anchored onto the membrane via thiol–maleimide conjugation. (B) Fluorescence intensity traces of His-tag/Ni-NTA-mediated TEV protease recruitment to the membrane at varying concentrations of soluble peptide substrate (0, 0.25, 0.5, and 1 mM), with corresponding TIRF images at 300 s shown above the traces, alongside quantitative intensity analysis. Increasing the soluble substrate concentration suppresses TEV protease recruitment to the membrane. (C) Kinetic traces from three replicates of TEV proteolysis under two levels of surface crowding (0 and 0.4 mol % PEG5000-PE) at varying concentrations of soluble peptide substrate (0, 0.25, and 1 mM; black, red, and blue, respectively), showing that higher 2D surface crowding minimizes kinetic differences caused by competition from the solution-phase substrate.
